# Dissociable brain networks support confidence estimation, maintenance and reporting in human metaperception

**DOI:** 10.64898/2026.12.28.777224

**Authors:** Zhiwei Wang, Yusuke Murayama, Nikos K Logothetis, Vishal Kapoor

## Abstract

Metacognition enables self-evaluation of cognitive processes, e.g. confidence judgements. Yet the neural mechanisms supporting confidence estimation, maintenance, and reporting remain unclear, partly due to their temporal ambiguity and overlap with other cognitive processes. Using functional magnetic resonance imaging and a paradigm temporally separating these phases while controlling for concurrent cognitive factors, we identified dissociable networks supporting each stage. Confidence estimation engaged a fronto-insular-parietal network in which the anterior lateral prefrontal cortex activity tracked individual differences in metacognitive sensitivity. Confidence maintenance recruited a network resembling the verbal working-memory system. Confidence reporting involved a fronto-insular-temporal network. The dorsal anterior cingulate cortex exhibited functional subdivisions during confidence estimation and reporting. The anterior insular cortex was consistently engaged across all phases, suggesting a central role in metacognitive processing. These findings reveal a temporally organized neural architecture underlying human metacognition and provide a new framework for future studies of metacognitive processes.

**Highlights:** 1. This study identified dissociable neural networks underlying confidence estimation, maintenance, and reporting while controlling for confounding cognitive processes.

2. The anterior lateral prefrontal cortex (Brodmann area 47) tracks metacognitive sensitivity during confidence estimation.

3. The anterior insular cortex is consistently engaged in confidence estimation, maintenance, and reporting.

4. The dorsal anterior cingulate cortex shows functional dissociation: its dorsal part supports confidence estimation, while the ventral part supports confidence reporting.

**Significance statement:** Metacognition is the ability to evaluate confidence associated with our decisions. The neural processes underlying confidence estimation, maintenance, and reporting have often been temporally conflated. We therefore designed a temporally structured paradigm to separate these three stages. Functional magnetic resonance imaging revealed that they rely on partially distinct neural substrates. Confidence estimation engaged a fronto-insular-parietal network, within which prefrontal activity tracking how accurately individuals evaluated their own decisions; confidence maintenance recruited a network akin to that engaged in verbal working memory; and a fronto-insular-temporal network was associated with confidence reporting. Distinct subdivisions of the dorsal anterior cingulate cortex were associated with confidence estimation and reporting. These findings provide a temporally resolved framework for understanding the neural organization of human metacognition.

## Introduction

Metacognition refers to the capacity to monitor, evaluate, and regulate one’s own cognitive processes, extending beyond the execution of routine, primary (or first-order) tasks. This cognitive faculty often involves self-reflective awareness and is considered critical for adaptive behavior (Miyoshi et al., 2025). Converging evidence suggests that metacognition is supported by brain networks distinct from those underlying primary cognition (Del Cul et al., 2009; Fleming et al., 2014; Mazancieux et al., 2023; Miyamoto et al., 2017; Rahnev et al., 2016; Rouault et al., 2018; Rounis et al., 2010; Shekhar & Rahnev, 2018; Simons et al., 2010).

A principal domain of metacognition is metaperception, the introspective monitoring of one’s own perception and the associated perceptual decisions. It is typically studied through paradigms in which a primary perceptual decision-making task is followed by a confidence report reflecting the subjective estimate of the individual about the accuracy of their decision (Mamassian, 2020; Miyoshi et al., 2025). However, metaperception is typically intertwined with a primary cognitive process such as a decision as well as other cognitive processes such as attention, working memory, motor planning, and action (Fleming & Dolan, 2012; Pereira et al., 2020; Rahnev, 2021; Yeon et al., 2020). Therefore, it has been challenging to isolate metacognitive signals from these confounding processes. Previous attempts at addressing these confounds have utilized experimental designs including suitable controls related to some of the aforementioned cognitive variables and identifying neural activity correlated with confidence levels. These works have implicated a broad network of regions in meta-perceptual judgments including the frontal lobe (for example, anterior prefrontal cortex (PFC), dorsolateral PFC, ventromedial and dorsomedial PFC and inferior frontal gyrus), parietal lobe (for instance, precuneus and lateral parietal cortex), cingulate cortex (like dorsal anterior cingulate cortex), insula, and striatum (Grimaldi et al., 2015; Rahnev, 2021; Vaccaro & Fleming, 2018).

Despite these advances, a mechanistic understanding of metaperception remains incomplete. We posit that a key reason is that confidence related processes during metaperception possibly involve three temporally and functionally distinct stages: confidence estimation, an initial metacognitive judgment of decision accuracy; confidence maintenance, the retention of this internal estimate in working memory; and confidence reporting, the translation of the maintained estimate into an explicit behavioral response. However, the neural contributions to these distinct phases is not well understood, since previous works have largely focused on post-decisional confidence reports in which participants express confidence after completing the primary decision (Fleming, Dolan, et al., 2012; Hilgenstock et al., 2014; Morales et al., 2018). This paradigm conflates at least two distinguishable operations: confidence estimation and confidence reporting, because evidence suggests that confidence estimation may continue after the primary decision and evolve until the moment of reporting (Desender et al., 2021; Hilgenstock et al., 2014; Miyoshi et al., 2025; Moran et al., 2015; Stone et al., 2022). Moreover, a second line of work indicates that confidence estimation can occur concurrently with the primary decision process or, if sequential, is closely intertwined with it (Baranski & Petrusic, 2001; Dotan et al., 2018; Faivre et al., 2018; Kiani & Shadlen, 2009; Vivar-Lazo & Fetsch, 2025). In such cases, the subjects may maintain the computed confidence estimate in working memory during the interval between the decision and the confidence report (Middlebrooks & Sommer, 2012; Ning et al., 2026; So & Stuphorn, 2016). In summary, confidence can be formed either in parallel with or following the primary decision, and neural activity observed during the interval between the primary decision and confidence reporting may reflect ongoing confidence estimation or the maintenance of that estimate. This temporal ambiguity among the three phases complicates efforts to isolate their distinct neural correlates and obscures the specific brain mechanisms underlying each. Therefore, it is essential to conduct a systematic investigation which disentangles these components temporally.

To address this gap, here we developed an experimental paradigm designed to disentangle the neural substrates of the three confidence-related phases while controlling for confounding cognitive processes. Our paradigm consisted of a metacognition condition and a control condition. In the metacognition condition, participants performed a primary perceptual decision-making task, formed a confidence estimate about their decision, which was maintained for a period, and subsequently reported. In the control condition, participants performed the same primary task, following which they completed a visual object working memory task. Notably, no confidence estimation was required in the control condition. Thus, the control condition matched the metacognition condition across various cognitive processes except confidence. This approach allowed us to not only map brain networks associated with the three phases and disentangle them from signals associated with the primary decision, motor planning and output, but also examine the relationship between them and perceptual sensitivity, confidence levels, and metacognitive ability. Furthermore, it gave an opportunity to characterize shared and specific components across the brain networks underlying different confidence related processes.

## Results

Twenty-seven participants completed two types of behavioral tasks presented in blocks: metacognition block (MCB) and delayed-(non)match-to-sample (DS) block (DSB) while being scanned in a 3T MRI scanner. During the MCB, participants first reported the direction of motion (named primary response) in a random-dot-motion direction discrimination (RDM) task. Following this, they were required to generate confidence ratings regarding the correctness of their decisions, which they reported after an eight-second delay through wagering (Clifford et al., 2008; Persaud et al., 2007) (**Fig. 1A**). Herein, the eight-second delay was designed to separate confidence reporting from confidence estimation. Early studies have suggested that iconic memory lasts around 0.5 seconds(Coltheart, 1980; Sligte et al., 2008) and fragment visual short-term memory lasts around 4 seconds(Sligte et al., 2008). Given this, we posit that the information available for making a confidence estimate is temporally constrained, thus enforcing the participants to form a confidence estimate during or tightly following the primary decision. During the delay, participants were required to remember their confidence estimates. Following this, the subjects made a second response in a wagering task, wherein they placed bets (high or low) based on their confidence to maximize their scores according to the payoff matrix (**Fig. 1A**). Here, we assessed participants’ confidence indirectly using a wagering paradigm, in which high and low bets indexed high and low confidence respectively. The payoff matrix was designed such that, assuming chance-level performance on the RDM task, the expected payoff for the low-bet option exceeded that of the high-bet option (2 versus 1.5 points). Consequently, when participants were genuinely uncertain, selecting the low bet yielded a higher expected reward than selecting the high bet. This incentive structure discouraged indiscriminate high betting and encouraged participants to choose the low-bet option when uncertain, thereby promoting more accurate reporting of subjective confidence (Clifford et al., 2008; Weise, 2024). The motor actions associated with betting options were represented by symbols of which the identity and positions were randomized across trials, ensuring that participants could not plan their motor responses during the delay.

**Fig. 1.**
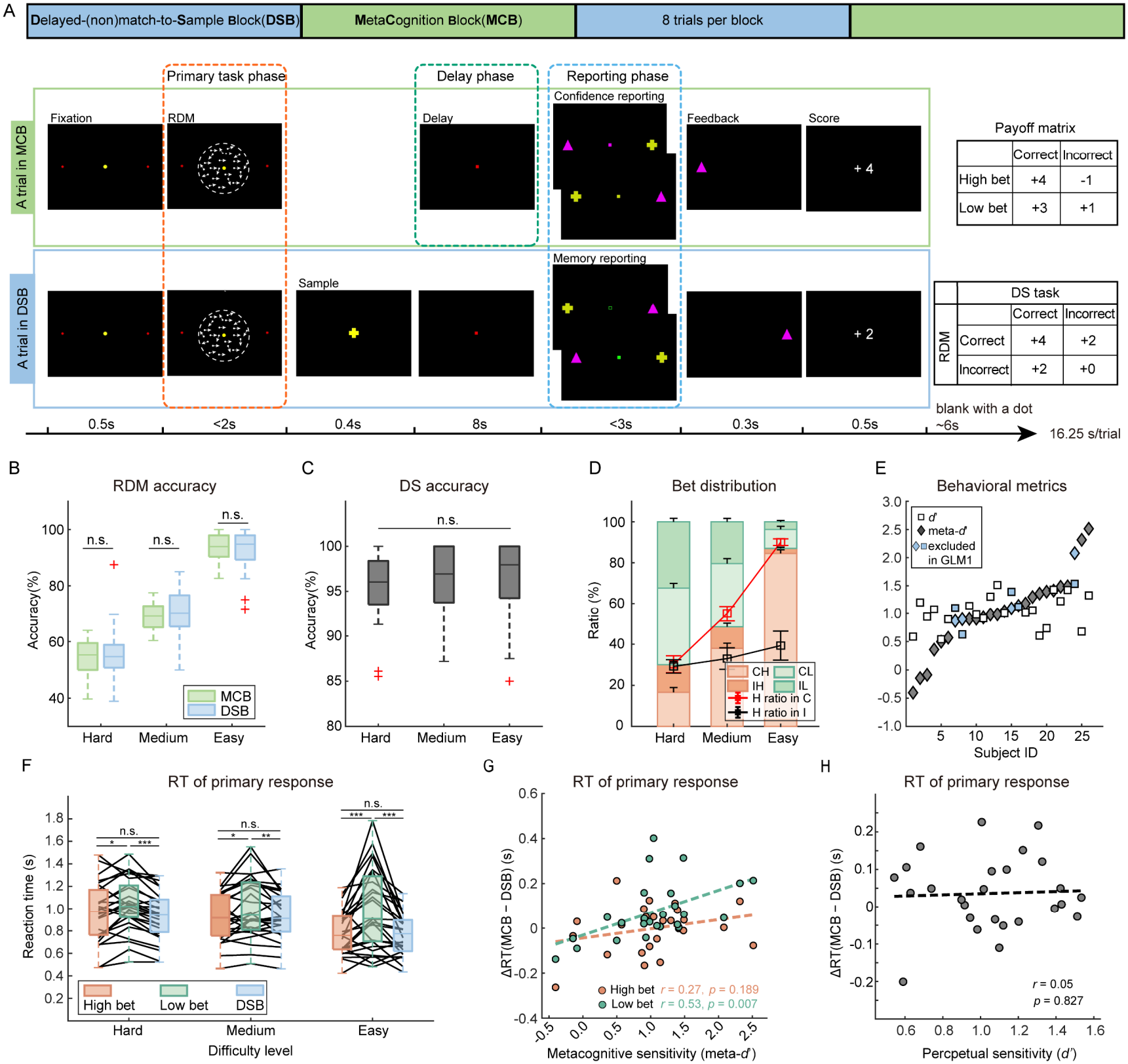
Experimental design and behavioral results. (**A**) Experimental design. The experiment consisted of two block types: the MetaCognition Block (MCB) and the Delayed-(non)match-to-Sample (DS) Block (DSB). Each trial was comprised of two sequential tasks. In the MCB, participants performed a random-dot-motion (RDM) direction discrimination task (primary task phase) and were instructed to generate a confidence estimate about their decision being correct. This was followed by a delay period (delay phase) during which the confidence estimate was maintained, and finally a confidence report by placing a bet (reporting phase). Points were awarded based on a predefined payoff matrix. The DSB served as a control condition in which participants performed the same primary task but without the requirement of confidence judgments. Instead, immediately after the primary response, a sample stimulus was presented and maintained in working memory during the delay period. At the end of the delay, participants reported the remembered sample by selecting either the symbol matching the sample or the alternative symbol, as instructed by a central cue. (**B**) Accuracy of the RDM task across three difficulty levels in MCB and DSB. (**C**) Accuracy of the delayed-(non)match-to-sample task across the three difficulty levels. (**D**) Distribution of high and low bets across difficulty levels. Bar heights represent the group means; error bars on the bars denote standard error of the mean (SEM). Red and black lines indicate the proportion of high bets in correct and incorrect trials, respectively. (**E**) Scatter plot of primary task sensitivity (*d*’) and metacognitive sensitivity (meta-*d*’) for individual participants, sorted by ascending meta-*d*’. Blue dots indicate participants who lacked either one difficulty level (e.g., the medium level) or one required trial type within the medium level (e.g., IH trials). These participants were excluded from phase-specific analyses (GLM1, see **Methods**). (**F**) Comparison of the primary-response reaction times (RT_pr_) across the high-bet, low-bet and DSB trials across difficulty levels. (**G**) Relationship between metacognitive sensitivity (meta-*d*’) and the RT difference (ΔRT) of the primary response between MCB and DSB, shown separately for high- and low-bet trials. (**H**) Relationship between perceptual sensitivity (*d*’) in the MCB and the RT difference (ΔRT) of the primary response between MCB and DSB. The *p* values are FDR corrected. For panel B, C, and F, the line in the box indicates the median, and the bottom and top edges of the box indicate the 25th and 75th percentiles, respectively. The whiskers extend to the most extreme data points not considered outliers, and the red crosses indicate the outliers. For panel F, each black line represents one participant. H, high bet; L, low bet; C, correct; I, incorrect. CH, correct response with a high bet; CL, correct response with a low bet; IH, incorrect response with a high bet; IL, incorrect response with a low bet. * *p*<0.05; ** *p*<0.01; *** *p* < 0.001; n.s., not significant.

The DSB served as the control block, wherein participants performed the same RDM task but without a requirement to generate confidence. Instead, the RDM task was followed by a delayed-(non)match-to-sample task. Immediately after the primary response, a sample stimulus, randomly selected from the two betting-option symbols used in the MCB, was presented. After an 8-s delay, during which participants were required to maintain the sample in working memory, they reported its identity by selecting one of two symbols presented at the end of the delay.

Each trial was divided into three phases: (i) the primary task phase, spanning from the onset of random dots stimulus to the primary response, operationalized as the confidence estimation phase in the MCB; (ii) the delay phase, corresponding to confidence maintenance in the MCB; and (iii) the reporting phase, from the onset of the two options to the second response, operationalized as the confidence reporting phase in the MCB (**Fig. 1A**). Each type of block consisted of 160 trials, wherein the coherence levels of the random dots were varied (see **Methods**). Below, we first describe the psychophysical results attesting that subjects engaged in metacognitive processing followed by the findings from functional imaging.

### Behavioral validation of metacognitive judgments

We modulated metacognitive processing by manipulating task difficulty, which was realized by varying the coherence of moving dots. Previous work has suggested that task difficulty affects metacognitive judgement (Georgiadis & Efklides, 2000; Rahnev, 2025; Shekhar & Rahnev, 2021; Sherman & Seth, 2021). Therefore, we compared conditions across subjects, where task difficulty was matched. This was done by categorizing the trials into three different difficulty levels – hard, medium and easy – based on the subject’s accuracy of the RDM task at each coherence. Briefly, for each subject, we first fitted a psychometric function relating accuracy in the primary task with motion coherence. Based on this curve, we defined two accuracy thresholds, 60% and 80%, and identified the corresponding coherence thresholds. Trials with coherences below the coherence corresponding to the accuracy of 60% were classified as hard level and those above the coherence corresponding to the accuracy of 80% as easy level. The coherences in between the two thresholds were classified as medium level (**Supplementary Fig. 1A**, See **Methods** for details). This classification yielded comparable trial numbers across the three difficulty levels (chi-square test, *p* = 0.143; **Supplementary Fig. 1B**). Data analysis focused on trials aggregated from each difficulty level.

We first examined whether primary task performance differed between the two block types. A two-way repeated-measures ANOVA assessed the effects of block type and difficulty level on accuracy of the primary task. The results revealed no statistically significant differences between the two types of blocks (F(1,24) = 1.84 × 10^-4^, *p* = 0.989; MCB: hard, 54.26 ± 1.30%; medium, 69.11 ± 0.95%; easy, 93.78 ± 0.97%; DSB: hard, 55.42 ± 1.87%; medium, 70.33 ± 1.60%; easy, 92.24 ± 1.52%, **Fig. 1B**). This suggests that the brain activity related to the performance on the primary task in the two types of blocks can be compared. Performance on the delayed-(non)match-to-sample task showed no statistically significant differences across the three difficulty levels (F(2,48) = 0.57, *p* = 0.571, one-way repeated-measures ANOVA; hard, 95.67 ± 0.76%; medium, 96.52 ± 0.71%; easy, 96.71 ± 0.82%, **Fig. 1C**), confirming that the primary task difficulty did not influence performance in the memory task.

Next, we examined if the participants’ wagering behavior reflected appropriate confidence reporting, an indicator of metacognitive behavior. The proportion of high bets increased as task difficulty decreased (**Fig. 1D**), indicating increased confidence with decreasing task difficulty. The proportion of high bet increased in both correct and incorrect trials across task difficulty, but more steeply for correct trials (**Fig. 1D**), consistent with previous reports (Hellmann et al., 2024; Kiani et al., 2014; van den Berg, Zylberberg, et al., 2016; Vivar-Lazo & Fetsch, 2025). These results indicate that the subjects exhibited metacognitive behavior.

Given that the subjects engaged in metacognitive behavior, we wanted to quantify their perceptual and metacognitive performance. This was done by estimating the perceptual sensitivity (*d*’) and the metacognitive sensitivity (meta-*d*’), respectively, in accordance with signal detection theory (Fleming & Lau, 2014; Maniscalco & Lau, 2012) through a hierarchical Bayesian estimation (Fleming, 2017). In particular, meta-*d*’ measures how accurately confidence discriminates between correct and incorrect decisions. According to the signal detection theory, extremely difficult tasks lacking sufficient information yield low decision accuracy (small *d*’). Conversely, extremely easy tasks, where uncertainty is minimal, result in high accuracy (large *d*’). Accordingly, the meta-*d*’ calculated under these circumstances are expected to be also small and large, respectively. Consistent with this theory, the estimate of average *d*’ was 0.26 ± 0.08 and 3.03 ± 0.13 (mean ± SD) for the hard and easy conditions, respectively, while the corresponding meta-*d*’ values were 0.09 ± 0.12 and 3.26 ± 0.17, comparable to those reported previously (Rahnev, 2025). Nevertheless, estimates of meta-*d*′ become less informative at extreme levels of task performance (Fleming & Lau, 2014; Maniscalco & Lau, 2012). Under these conditions, meta-*d*′ may not reliably capture individual differences in metacognitive ability. Therefore, we utilized the medium level trials to estimate *d*’ (1.07 ± 0.06) and meta-*d*’ (1.04 ± 0.13) as a measure of participants’ perceptual and metacognitive sensitivity. Notably, these meta-*d*’ and *d*’ estimates were not significantly correlated (Pearson’s correlation, r(24) = 0.31, *p* = 0.127, **Fig. 1E**), which is consistent with previous reports (Fleming, Huijgen, et al., 2012; Fleming et al., 2010).

### Temporal locus of confidence estimation

We next examined the temporal locus of confidence estimation—whether it occurs primarily during the primary task phase or during the reporting phase—by investigating the relationship between the reaction times (RTs) of the primary response and the confidence report.

Previous studies have shown that requiring a confidence estimate prolongs the RT of the primary response (RT_pr_) compared with decisions made without confidence estimation (Baranski & Petrusic, 2001; Double & Birney, 2024; Lei et al., 2020; Li et al., 2024; Petrusic & Baranski, 2003). Consistent with these findings, we found that the RT_pr_ in MCB were significantly longer than those in DSB across all difficulty levels (hard level: t(26) = 4.90, *p* = 6.53 × 10^-5^; medium level: t(25) = 1.88, *p* = 0.036; easy level: t(25) = 3.53, *p* = 0.001; right-tail paired t-test, False Discovery Rate (FDR) corrected). Interestingly, these differences were driven by low-bet, rather than high-bet trials. Low-bet trials showed significantly longer RTs in MCB than in DSB at all difficulty levels (hard level: t(26) = 6.33, *p* = 1.59 × 10^-6^; medium level: t(24) = 2.82, *p*= 0.005; easy level: t(23) = 4.05, *p* = 3.76 × 10^-4^; right-tail paired t-test, FDR corrected, **Fig. 1F**), whereas such an effect was not observed for high-bet trials (hard level: t(25)= 0.97, *p* = 0.451; medium level: t(25) = -0.03, *p* =0.513; easy level: t(25) = 0.53, *p* = 0.451; right-tail paired t-test, FDR corrected, **Fig. 1F**).

Given the specificity of these differences, we wondered whether the differences of RT_pr_ between the two blocks were related to metacognitive ability across subjects. To this end, we computed the RT_pr_ difference (ΔRT) by subtracting the mean RT_pr_ in DSB (where confidence estimation was not necessary) from the mean RT_pr_ in MCB (where confidence estimation was required) for each subject. Interestingly, the ΔRT for medium level trials was significantly correlated with metacognitive sensitivity (Pearson’s r(24) = 0.55, *p* = 0.003), but not in case of hard (Pearson’s r(24) = -0.06, *p* = 0.788) and easy level trials (Pearson’s r(23) = 0.09, *p* = 0.655). Because the RT_pr_ in MCB was significantly longer than that in DSB only for low-bet trials (**Fig. 1F**) – that is, differences in reaction time (ΔRT) occurred under low-confidence conditions – we examined whether this effect was also associated with metacognitive sensitivity. We found that the correlation (at medium level) of ΔRT with metacognitive sensitivity was significant for low-bet trials (Pearson’s r(23) = 0.53, *p* = 0.007) but not for high-bet trials (Pearson’s r(24) = 0.27, *p* = 0.189) (**Fig. 1G**). Moreover, the ΔRT in the medium level was not significantly correlated with perceptual sensitivity (Pearson’s r(24) = 0.05, *p* = 0.827, **Fig. 1H**) and metacognitive efficiency (meta-*d*’/*d*’; Pearson’s r(24) = 0.00, *p* = 0.992). These results suggest that the ΔRT is specifically related to metacognitive sensitivity rather than perceptual performance and metacognitive efficiency.

Previous work has also revealed that the RT_pr_ inversely correlates with confidence level (Kiani et al., 2014; Petrusic & Baranski, 2003; Rahnev et al., 2020) and task difficulty (Baranski & Petrusic, 1998; Kiani et al., 2014; Petrusic & Baranski, 2003). We therefore tested whether our data exhibited similar patterns. To answer this, we examined the effects of confidence level, task difficulty and their interaction on RT_pr_ by a two-way repeated-measures ANOVA. Consistent with previous work, we observed significant main effects of confidence level (F(1,21) = 15.75, *p* = 7.00 × 10^-4^) and task difficulty (F(2,42) = 11.75, *p* = 8.84 × 10^-5^). Post-hoc tests (Bonferroni-corrected) revealed that RT_pr_ was shorter in high-bet than low-bet trials across all difficulty levels (hard level: *p* = 0.014; medium level: *p* = 0.032; easy level *p* = 0.001; **Fig. 1F**). Importantly, the interaction between these factors was also significant (F(2,42) = 3.91, *p* = 0.028), indicating that the effect of task difficulty on RT_pr_ depended on confidence level. Further analyses revealed that task difficulty modulated RT_pr_ only in high-bet trials. Specifically, within high-bet trials, RT_pr_ was shorter for easy level trials than for both hard (*p* = 2.02 × 10^-4^) and medium level trials (*p* = 2.41 × 10^-5^). No significant difference was observed between hard and medium level trials (*p* = 1.000). In contrast, for all low-bet trials, task difficulty had no significant effect (all *p* > 0.05). One possible explanation is that, in low-bet trials, RT_pr_ is dominated by processes related to confidence estimation, thereby masking potential differences associated with task difficulty. This interpretation is consistent with our earlier finding that RT_pr_ was selectively prolonged in low-bet trials in MCB relative to DSB. Together, these results suggest that confidence estimation is associated with a strong influence on RT_pr_, when subjects display low confidence.

Together, these RT_pr_ results provide behavioral evidence that confidence related processing is engaged during the primary decision phase in the MCB, in accordance with the intended task design. Next, we examined whether confidence estimation might also occur during the reporting phase.

Previous studies have also shown that the time required to evaluate and report confidence after the primary response is correlated with confidence level, task difficulty, accuracy on the primary task (Baranski & Petrusic, 2001; Hilgenstock et al., 2014; Moran et al., 2015; Pleskac & Busemeyer, 2010). However, in these paradigms, confidence reports typically followed shortly after the primary response, thus allowing participants to rely on perceptual information available in iconic memory (Moran et al., 2015; Pleskac & Busemeyer, 2010). In contrast, confidence was reported 8 seconds after the primary response in our paradigm, by which time stimulus-related sensory information should have largely decayed (Coltheart, 1980; Sligte et al., 2008). Under this condition, we hypothesized that if confidence estimation had already been completed earlier, reaction times for confidence reporting (RT_cr_) would display limited relationship with these factors.

To test this prediction, we conducted a three-way repeated measures ANOVA analyzing the effects of confidence level, task difficulty, and primary task performance (correct or incorrect) on the RT_cr_ (see **Methods**). We found a significant main effect of confidence level (F(1,18) = 15.20, *p* = 0.001), such that RT_cr_ of low-bet trials were significantly longer than that of high-bet trials across all difficulty levels ( hard level: t(25) = 3.95, *p* = 0.002; medium level: t(25) =2.87, *p* = 0.012; and easy level: t(23) = 2.70; *p* = 0.013; two-tail paired t-test, FDR corrected, **Supplementary Fig. 2A**). However, unlike previous studies (Baranski & Petrusic, 2001; Moran et al., 2015; Yu et al., 2015), neither task difficulty (F(1,18) = 0.77, *p* =0.393) nor the primary task performance (F(1,18) = 0.15, *p* =0.705) significantly influenced RT_cr_, and no interaction effects were observed. We note that the high-bet option was associated with the color of the central fixation. Given this, the main effect of confidence level may reflect differences in response selection criterion between betting options rather than ongoing confidence estimation.

Furthermore, we examined whether the RT_cr_ was correlated with individual metacognitive ability. Across all trial categories (CH, CL, IH, IL, high-bet, low-bet, good metacognitive, poor metacognitive, or all trials) and across all difficulty levels, the RT_cr_ was not significantly correlated with metacognitive sensitivity (Pearson’s and Spearman’s correlations, both p > 0.05/9, Bonferroni-corrected for 9 comparisons) or metacognitive efficiency (Pearson’s and Spearman’s correlations, both p > 0.05/9, Bonferroni-corrected for 9 comparisons). One caveat is that the RT of confidence reporting includes a motor-execution component that may vary across participants and could not be isolated in the present paradigm; further studies should attempt to dissociate decisional and motor contributions.

Taken together, these RT_cr_ results provide limited behavioral evidence that confidence estimation is engaged during the reporting phase, supporting the intended temporal dissociation implemented in our task design.

### Brain networks underlying each phase across the difficulty levels

Given that both primary task performance and reported confidence differed contingent to the task difficulty (**Fig. 1B** and **D**), we first aimed to characterize whether the neural networks associated with different phases were conserved or varied systematically across difficulty levels. Interestingly, a recent study reported that transcranial alternating current stimulation over the frontopolar cortex (FPC) selectively disrupted functional connectivity only during difficult, but not easy, metacognitive judgments (Kapetaniou et al., 2025), suggesting that the neural mechanisms supporting metacognition may differ across difficulty levels. Motivated by this possibility, we explored the networks involved in confidence estimation, maintenance, and reporting for each difficulty level. Confidence-estimation and confidence-reporting networks were identified by contrasting activity between MCB and DSB during the primary-task phase and the reporting phase, respectively. For confidence maintenance, we defined the network as regions showing significant delay-period activity relative to baseline in MCB. We did not define this network using a direct MCB-versus-DSB delay contrast for two reasons. Firstly, given limited understanding of the neural mechanism of confidence maintenance, we aimed to characterize the broader network of regions engaged during this phase. Secondly, it remains unclear whether maintaining a confidence estimate relies on mechanisms that are distinct from, or partly shared with, those supporting the maintenance of a visual-item in memory. Subtracting DSB delay activity could remove neural processes genuinely involved in maintaining confidence-related information (see **Methods**). The resulting networks are shown in **Supplementary Fig. 3** (N=21, Cortex: vertex-level p< 0.05, cluster-level corrected p< 0.05, cluster area >30mm^2^. Subcortical regions, voxel-level p<0.05, cluster-level GRF-corrected p<0.05). We quantify the similarity among networks across different difficulty levels by computing a spatial correlation between two networks (see **Methods**). This analysis revealed high spatial similarity in the networks for confidence estimation and maintenance (**Supplementary Fig. 3A**, **3B**, **4A** and **B**), but not for confidence reporting (**Supplementary Fig. 3C** and **4C**).

Across all different difficulty levels, confidence estimation consistently engaged the anterior lateral PFC, inferior frontal gyrus (IFG), dorsal anterior cingulate cortex (dACC), inferior parietal lobule, anterior insular cortex (AIC), visual cortex, and striatum (**Supplementary Fig. 3A**). Confidence maintenance involved AIC, supplementary motor area (SMA), premotor cortex (PMC), IFG, superior temporal sulcus (STS) and thalamus (**Supplementary Fig. 3B**). In contrast, the brain network supporting confidence reporting differed markedly at the easy level compared to the hard and medium levels (**Supplementary Fig. 3C** and **4C**). At hard and medium levels, confidence reporting engaged AIC, IFG, dACC, superior frontal gyrus (SFG), STS, visual cortex, and thalamus, whereas at easy level, confidence reporting activated superior parietal cortex, SFG, middle temporal cortex (MT), and visual cortex (**Supplementary Fig. 3C**). Based on these findings, we pooled trials across all the three difficulty levels for analyses of confidence estimation and maintenance. For confidence reporting, however, we combined only the hard and medium levels and excluded the easy condition from further analysis. This exclusion was motivated by the behavioral distribution: 82.83% of easy trials were correct and high bets (CH) trials, resulting in insufficient trial numbers to reliably characterize the brain activity across various conditions (i.e. high and low confidence, correct and incorrect primary decision).

### Brain networks underlying confidence estimation

We identified brain regions associated with confidence estimation by comparing activity during the primary-task phase between the MCB and the DSB across all trials. The contrast revealed 18 significant clusters, encompassing a distributed fronto–insular–parietal network. This network included bilateral anterior lateral PFC (alPFC, Brodmann area 47 (BA47)), inferior frontal gyrus (pars opercularis, IFGope, BA48), AIC (BA47), dACC (BA32), inferior parietal cortex (left angular gyrus (AG, BA39) and bilateral supramarginal gyrus (SMG, BA40)), visual occipital cortex (VOC, BA17), striatum, left dorsolateral PFC (dlPFC, BA9), left superior frontal gyrus (SFG, BA8), left superior parietal lobule (BA7) and right cerebellum, (N=27. Cortex: vertex-wise FDR-corrected q < 0.05, cluster area > 30 mm². Subcortical regions: voxel-wise *p* < 0.05, cluster-level *p* < 0.05, Gaussian Random Field (GRF) corrected, **Fig. 2A**, **Supplementary Fig. 5A**, see **Supplementary Table 1** for anatomical information about each cluster).

**Fig. 2.**
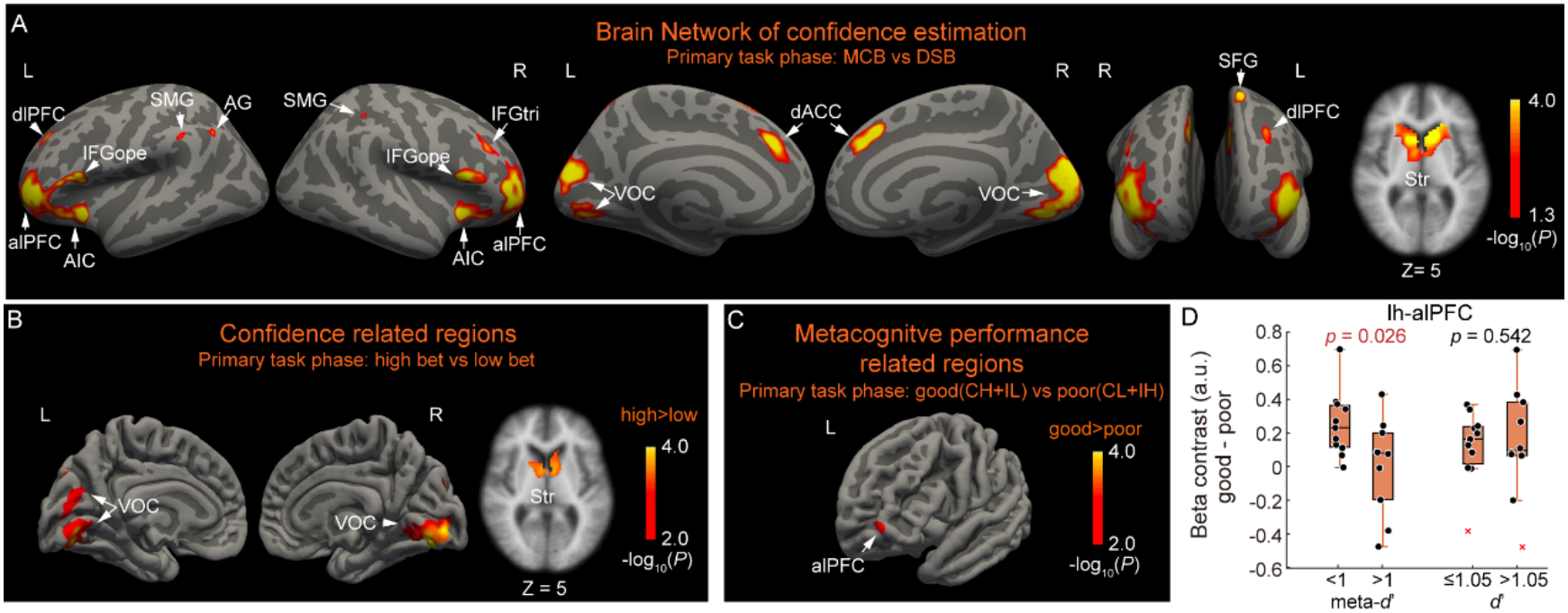
Brain activity associated with confidence estimation. (**A**) Brain regions showing higher activity during the primary task phase in the MCB than in the DSB (Cortex: vertex-wise FDR-corrected q < 0.05, cluster area > 30 mm². Subcortical regions: voxel-wise p < 0.05, cluster-level GRF-corrected p < 0.05). (**B**) Brain regions showing significant difference in activity between high-bet and low-bet trials (Cortex: vertex-wise threshold p< 0.01, cluster-level threshold p<0.05, and cluster area > 30 mm^2^. Subcortical regions: voxel-wise p < 0.01, cluster-level GRF-corrected p < 0.05). (**C**) Brain regions showing significant difference in activity between trials with good (CH and IL) and poor (CL and IH) metacognitive performance (vertex-wise threshold p< 0.01, cluster-level threshold p<0.05, and cluster area > 30 mm^2^). (**D**) Difference in left anterolateral prefrontal cortex (alPFC) activity between trials with good and poor metacognitive performance in participant groups stratified according to meta-*d*’ or *d*’. L, left hemisphere; R, right hemisphere. alPFC, anterolateral PFC; dlPFC, dorsolateral PFC; IFGope, pars opercularis of inferior frontal gyrus; IFGtri, pars triangularis of inferior frontal gyrus; AIC, anterior insular cortex; AG, angular gyrus; SMG, supramarginal gyrus; dACC, dorsal anterior cingulate cortex; VOC, visual occipital cortex; SFG, superior frontal gyrus; Str, striatum. CH, correct response with a high bet; CL, correct response with a low bet; IH, incorrect response with a high bet; IL, incorrect response with a low bet.

Having identified regions preferentially activated during the MCB, we next asked whether activity of these regions tracked key psychophysical features of metacognitive processing. Firstly, we identified regions where neural activity changed with confidence level by contrasting high-bet and low-bet trials. Bilateral VOC, striatum and right cerebellum exhibited stronger activation in high-bet trials (N=21, voxel-level *p*<0.01, cluster-level corrected *p*<0.05, **Fig. 2B**, see **Supplementary Table 2** for anatomical details). These findings are consistent with previous reports (Gherman & Philiastides, 2018; Mazor et al., 2020; Molenberghs et al., 2016; Qiu et al., 2018). Given that the activity in these regions was associated with confidence level, we wondered if the observed activations displayed any systematic relationship with metacognitive ability. We assessed this by computing an across-subject correlation between various regional beta estimates (primary task phase versus baseline during MCB, MCB vs DSB, high-bet vs low-bet contrasts) and the behavioral measures of metacognitive ability (metacognitive sensitivity and efficiency). All these tests did not show a significant correlation (Pearson’s and Spearman’s correlation, all p > 0.05, FDR corrected), suggesting that activity related to confidence level in these regions during the confidence estimation phase does not directly predict individual differences in metacognitive ability.

As metacognition requires assessing one’s decision accuracy, neural activity in regions supporting this computation should therefore vary with metacognitive performance, defined as the correspondence between primary-task accuracy and confidence. We classified trials as good metacognitive trials when confidence was congruent with performance, including correct–high-bet (CH) and incorrect–low-bet (IL) trials, and as poor metacognitive trials when confidence was incongruent with performance, including correct–low-bet (CL) and incorrect–high-bet (IH) trials. We then compared activity between good and poor metacognitive trials to identify neural activity associated with metacognitive performance. The analysis revealed that activity in a subregion of left alPFC (BA47, cluster-centroid MNI coordinates [X, Y, Z] = [-36.1, 53.4, -4.1]) was significantly stronger during good in comparison to poor metacognitive trials (N=21; voxel-level *p* < 0.01, cluster-level corrected *p* < 0.05, **Fig. 2C**). Notably, the activity difference between good and poor metacognitive trials (Δβ_good-poor_) in this region exhibited a significant negative monotonic association with metacognitive sensitivity across participants (Spearman’s r(19) = −0.54, *p* = 0.012, leave-one-out cross-validation (LOOCV)). Higher metacognitive sensitivity was associated with a smaller Δβ_good-poor_. This relationship was not observed for perceptual sensitivity (*d*’, Spearman’s r(19) = -0.17, *p* = 0.449) or the metacognitive efficiency (meta-*d*’/*d*’, Spearman’s r(19) = -0.38, *p* = 0.094)), indicating specificity to metacognitive sensitivity. Moreover, left alPFC activity considered separately for good or poor metacognitive trials did not correlate with metacognitive sensitivity (good: Spearman’s r(19) = -0.19, *p* = 0.396; poor: Spearman’s r(19) = 0.20, *p* = 0.380). This indicates that it is the contrast between good and poor metacognitive performance that best captures individual metacognitive sensitivity. To further substantiate this finding, participants were divided into low- and high-metacognitive-sensitivity groups based on meta-*d*′ (threshold = 1.0; N = 11 (meta-*d*′ < 1) and 10 (meta-*d*′ > 1), respectively. The *d*′ in the two groups did not exhibit significant difference (*p* = 0.597, two-tailed Mann-Whitney U test)). Consistent with the correlation analysis, the Δβ_good-poor_ was significantly larger in the low meta-*d*’ group than in the high meta-*d*’ group (*p* = 0.026, right-tailed Mann-Whitney U test, **Fig. 2D**). No such group difference was observed when participants were classified by perceptual sensitivity (*d*′, threshold = 1.05; N = 11 (*d*′ ≤ 1.05) and 10 (*d*′ > 1.05), respectively; *p* = 0.542, two-tailed Mann-Whitney U test, **Fig. 2D**). Together, these findings suggest that the alPFC plays a critical role in metacognitive judgement of perceptual decisions, consistent with prior reports (Miyamoto et al., 2026; Miyamoto et al., 2021). Importantly, these observations add further support to the conclusion that confidence estimation occurred during the primary task phase in the MCB task, as intended by our experimental design.

### Brain networks underlying confidence maintenance

Our task incorporated a delay period, during which the participants maintained a mnemonic representation of their confidence estimate for subsequent wagering. To isolate confidence maintenance from estimation and reporting processes, we focused on the midpoint of the delay period—an approach commonly used in the working memory studies to minimize contamination from adjacent task phases (Sreenivasan & D’Esposito, 2019; Zarahn et al., 1997) (See **Methods**). Contrasting the delay-period activity of all trials in the metacognition block with baseline revealed a distributed network of regions associated with confidence maintenance (N=27. Cortex: vertex-wise FDR-corrected q < 0.05, cluster area > 30 mm². Subcortical regions: voxel-wise p < 0.05, cluster-level GRF-corrected p < 0.05, **Fig. 3A** and **Supplementary Fig. 5B**, see **Supplementary Table 3** for anatomical details). This network included bilateral AIC (BA48), VOC (BA19) and thalamus extending to midbrain, left IFGope (BA44), SMA(BA6 and BA8), PMC (BA6), central sulcus (BA4), postcentral gyrus (BA3), STS (BA21), SMG (BA40), AG (BA39), alPFC (BA10), posterior insular cortex (BA48) and precuneus (BA7). Notably, the neural activity in the postcentral gyrus was greater for the low-bet trials compared to high-bet trials (N=21; voxel-level *p*<0.01, cluster-level corrected *p*<0.05, **Supplementary Fig. 6**). Importantly, no regions showed significant differences between good and poor metacognitive trials (N=21; voxel-level *p*<0.01, cluster-level corrected *p*<0.05), suggesting that this phase primarily involved maintenance of an already formed confidence estimate rather than its computation.

**Fig. 3.**
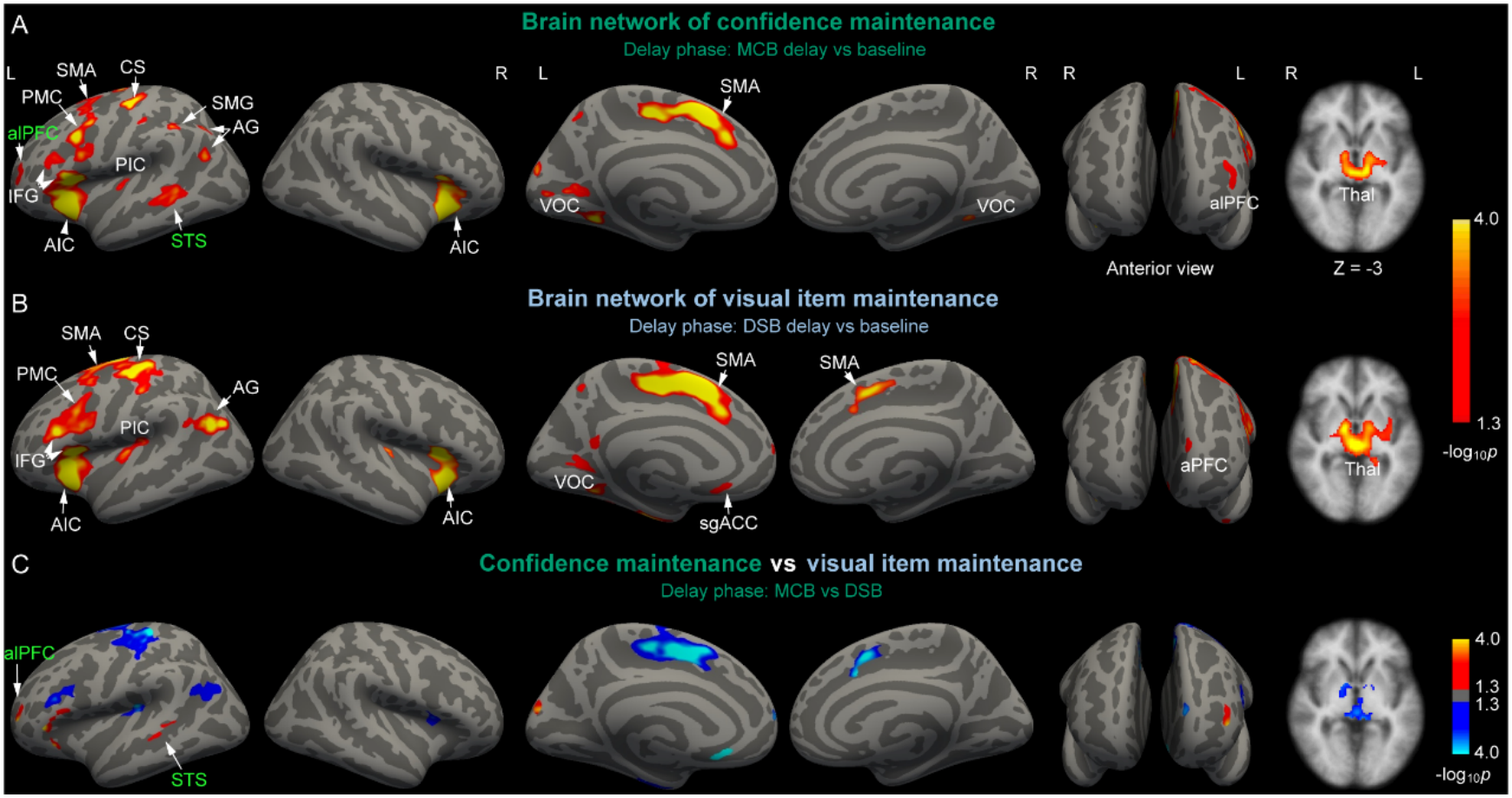
Brain networks underlying confidence maintenance and visual working memory. **(A)** Brain regions associated with confidence maintenance during the delay phase of the MCB. **(B)** Brain regions associated with maintenance of a visual item in working memory during the DSB. **(C)** Brain regions showing significant differences in activity between the confidence-maintenance network (A) and the visual working-memory network (B). For all panels, cortical surface maps were thresholded at vertex-wise FDR-corrected q < 0.05, with minimal cluster area >30 mm². Subcortical volume maps were thresholded using a voxel-wise p < 0.05 and a cluster-level GRF-corrected p < 0.05. L, left hemisphere; R, right hemisphere. alPFC, anterolateral PFC; IFG, inferior frontal gyrus; AIC, anterior insular cortex; PIC, posterior insular cortex; SMA, supplementary motor area; PMC, premotor cortex; CS, central sulcus; SMG, supramarginal gyrus; AG, angular gyrus; STS, superior temporal sulcus; VOC, visual occipital cortex; sgACC, subgenual anterior cingulate cortex; aPFC, anterior PFC; Thal, thalamus.

**Fig. 4.**
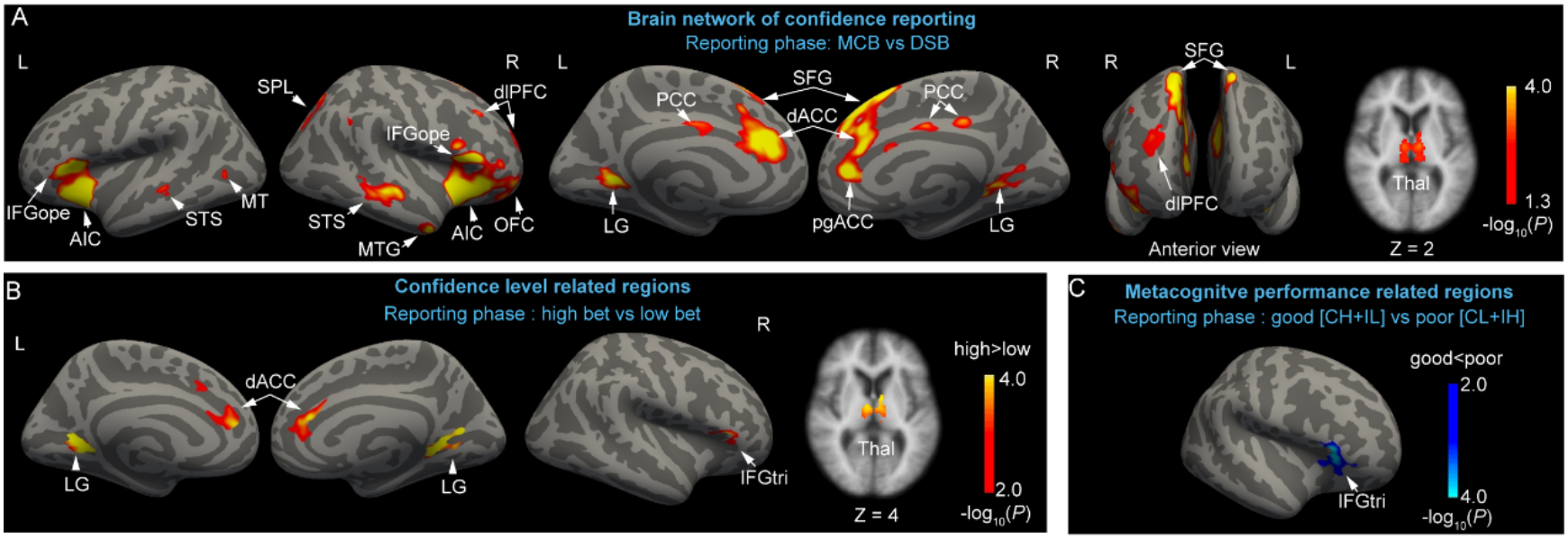
Brain activity associated with confidence reporting. (**A**) Brain regions showing higher activity during the reporting phase in the MCB than in the DSB (Cortex: vertex-wise FDR-corrected q < 0.05, cluster area > 30 mm². Subcortical regions: voxel-wise p < 0.05, cluster-level GRF-corrected p < 0.05). (**B**) Brain regions showing significant difference in activity between high-bet and low-bet trials (Cortex: vertex-wise threshold p< 0.01, cluster-level threshold p<0.05, and cluster area > 30 mm^2^. Subcortical regions: voxel-wise p < 0.01, cluster-level GRF-corrected p < 0.05). (**C**) Brain regions showing significant difference in activity between trials with good (CH and IL) and poor (CL and IH) metacognitive performance (vertex-wise threshold p< 0.01, cluster-level threshold p<0.05, and cluster area > 30 mm^2^). L, left hemisphere; R, right hemisphere. alPFC, anterolateral PFC; dlPFC, dorsolateral PFC; IFGope, pars opercularis of inferior frontal gyrus; IFGtri, pars triangularis of inferior frontal gyrus; SFG, superior frontal gyrus; AIC, anterior insular cortex; dACC, dorsal anterior cingulate cortex; pgACC, perigenual anterior cingulate cortex; PCC, posterior cingulate cortex; STS, superior temporal sulcus; MT, middle temporal area; MTG, middle temporal gyrus; SPL, superior parietal lobule; LG, lingual gyrus; Thal, thalamus. CH, correct response with a high bet; CL, correct response with a low bet; IH, incorrect response with a high bet; IL, incorrect response with a low bet.

The brain network associated with confidence maintenance closely resembles networks implicated in verbal working memory (Buchsbaum et al., 2005; Chein et al., 2003; Daniel et al., 2016; Emch et al., 2019; Smith & Jonides, 1997). This resemblance raises the possibility that confidence maintenance relies partly on general working-memory mechanisms. As working memory representations are supported by both content-specific and domain-general regions (Christophel et al., 2017), we wondered which regions within the confidence-maintenance network were specific to confidence, as opposed to generic working memory processes. To address this, we identified the network associated with visual-item maintenance by contrasting delay-period (midpoint) activity in DSB with baseline across all trials (N=27; cortex: vertex-wise FDR-corrected q < 0.05, cluster area > 30 mm². Subcortical regions: voxel-wise *p* < 0.05, cluster-level GRF-corrected *p* < 0.05, **Fig. 3B**, see **Supplementary Table 4** for anatomical details), and then compared this network with the confidence-maintenance network. Regions specific to confidence maintenance should not be present during the visual memory maintenance. This comparison revealed that the confidence maintenance additionally recruited alPFC and STS compared to visual item maintenance (**Fig. 3A** and **B**). A direct statistical comparison of the delay phases across the two types of blocks confirmed significantly stronger activation in alPFC and STS during confidence maintenance (N = 27; cortex: vertex-wise FDR-corrected q < 0.05, cluster area > 30 mm². Subcortical regions: voxel-wise *p* < 0.05, cluster-level GRF-corrected *p* < 0.05, **Fig. 3C**, see **Supplementary Table 5** for anatomical details). Together, these findings suggest that confidence maintenance engages both domain-general regions (such as bilateral SMA, AIC, left PMC, IFGope, inferior parietal lobule, and posterior insular cortex), and confidence-specific regions, particularly the alPFC and STS.

### Brain networks underlying confidence reporting

As noted above, the brain network supporting confidence reporting at the easy level differed markedly from that observed at hard and medium levels (**Supplementary Fig. 3C** and **4C**). Therefore, we restricted subsequent confidence-reporting analyses to the combined hard and medium trials. Brain regions associated with confidence reporting were identified by comparing reporting-phase activity between MCB and DSB across these trials. The contrast revealed 21 significant clusters, encompassing a distributed fronto–insular–temporal network. This network comprised frontal regions including bilateral dACC (BA32), IFG (BA45 and BA48), SFG (BA8), right orbitofrontal cortex (OFC, BA47), dlPFC (BA46), perigenual anterior cingulate cortex (pgACC, BA11), insular regions including bilateral AIC (BA47), temporal regions including bilateral STS, left middle temporal area (BA37) and middle temporal gyrus (BA20), parietal regions including bilateral posterior cingulate cortex (PCC, BA23), right superior parietal lobule (BA19), occipital regions including bilateral lingual gyrus (BA19), and subcortical regions including bilateral thalamus extending into brainstem and bilateral hippocampus (N=27. Cortex: vertex-wise FDR-corrected q < 0.05, cluster area > 30 mm². Subcortical regions: voxel-wise *p* < 0.05, cluster-level GRF-corrected *p* < 0.05, **Fig. 4A**, **Supplementary Fig. 5D**, see **Supplementary Table 6** for the anatomical details).

We next asked whether any regions in the network were modulated by confidence level or metacognitive performance. High-bet trials elicited greater activation than low-bet trials in bilateral dACC, lingual gyrus, thalamus, left AIC and pars triangularis of right inferior frontal gyrus (IFGtri) (N=21; voxel-level *p*<0.01, cluster-level corrected *p*<0.05, **Fig. 4B**, see **Supplementary Table 7** for anatomical details). Next, we assessed the relationship of the activity in these regions with metacognitive ability. This was done via a correlation analysis between regional beta values obtained from multiple contrasts (reporting phase versus baseline in MCB, MCB versus DSB, or high-bet versus low-bet trials) and behavioral measures of metacognitive sensitivity or efficiency. No significant correlations were observed using either Pearson’s or Spearman’s correlations (all *p* > 0.05, FDR corrected). Thus, activity differences related to confidence level during reporting did not robustly predict individual differences in metacognitive ability. When comparing good versus poor metacognitive trials, good metacognitive trials were associated with reduced activity in the right IFGtri (N=21; voxel-level *p*<0.01, cluster-level corrected *p*<0.05, **Fig. 4C**, see **Supplementary Table 8** for anatomical details). No regions showed increased activity for good compared to poor metacognitive trials (N=21; voxel-level *p*<0.01, cluster-level corrected *p*<0.05, **Fig. 4C**). Unlike the findings during the estimation phase (**Fig. 2C**), the difference in its activity between good and poor metacognitive trials during the reporting phase showed no significant association with either metacognitive sensitivity or metacognitive efficiency (Pearson and Spearman’s correlation, all p > 0.05). These results suggest that, in contrast to the confidence estimation phase, the reporting phase does not reflect active computation of confidence but rather the execution or expression of a previously formed metacognitive judgement.

### Comparing metacognitive brain networks across the three phases

Since confidence-related processing was observed across all three phases, we hypothesized that the regions shared among these networks might subserve a general role in metacognition. In order to find such regions, we performed a conjunction analysis to identify regions commonly activated during confidence estimation, maintenance, and reporting. Strikingly, a sub-region of the insular cortex, specifically AIC in both hemispheres was the area consistently engaged across all three phases (**Fig. 5A**). As a complementary model-free analysis, we extracted blood-oxygen-level-dependent (BOLD) signal changes from the bilateral AIC, time-locked to either the primary or the second response. Consistent with the model-based analysis, bilateral AIC exhibited greater BOLD responses in the MCB than in the DSB following both responses (**Fig. 5B**). These results suggest a pivotal role for the AIC in confidence estimation, maintenance and reporting.

**Fig. 5.**
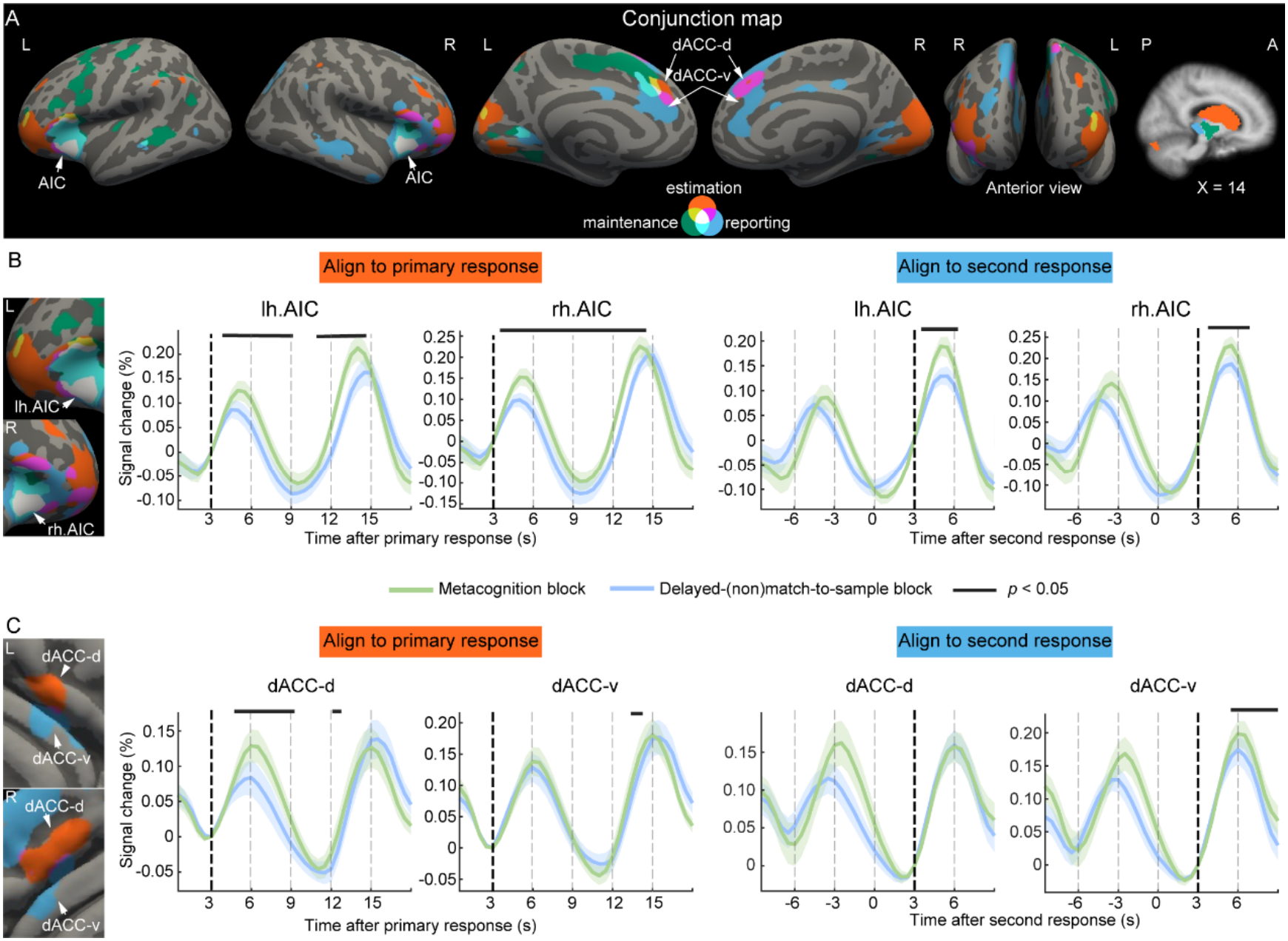
Comparison of metacognitive brain networks across the three phases. (**A**) conjunction map of the brain networks underlying confidence estimation (MCB versus DSB during primary task phase, Fig. 2A), confidence maintenance (MCB versus baseline during delay phase, Fig. 3A) and confidence reporting (MCB versus DSB during reporting phase, Fig. 4A). (**B**) Time courses of overlapping AIC (indicated in white in the left panel), aligned to the primary response and second response. (**C**) Time courses of the dorsal (dACC-d) and ventral (dACC-v) subdivisions of the dorsal anterior cingulate cortex (dACC), aligned to the primary response and the second response, respectively. The left panel shows the conjunction map of the confidence-estimation and confidence-reporting networks, displayed using a more stringent threshold (*p* < 0.0002) to illustrate the spatial segregation of the dACC-d and dACC-v subregions. Colors correspond to the processing phases shown in (A). For panel (B) and (C), time courses were aligned to 3 seconds after the primary or second response. Baseline activity was defined as the signal at 3s following the corresponding response. Horizontal bars above each time course indicate time points at which the signal change in the metacognition block was significantly greater than that in the delayed-(non)match-to-sample block (right-tailed paired *t* test, *p* < 0.05). L, left hemisphere; R, right hemisphere; AIC, anterior insular cortex; dACC, dorsal anterior cingulate cortex; dACC-d, dorsal subdivision of the dACC; dACC-v, ventral subdivision of the dACC.

Despite this shared involvement, overlap among the three networks was limited. To quantify their divergence, we computed Dice dissimilarity indices (i.e., the proportion of non-overlapping voxels relative to the union of voxels for each pair of brain networks; see **Method**). Dissimilarity was high across all comparisons: 0.89 between confidence estimation and maintenance, 0.80 between confidence estimation and reporting, and 0.75 between confidence maintenance and reporting, indicating substantial network differentiation. Because previous studies have often conflated confidence estimation and reporting (Baird et al., 2013; Fleming, Huijgen, et al., 2012; Mazor et al., 2020; McCurdy et al., 2013; Zizlsperger et al., 2014), we examined their dissociation in greater detail. Conjunction analysis (**Fig. 5A**) revealed that confidence estimation specifically engaged bilateral alPFC, VOC and striatum, whereas confidence reporting preferentially recruited bilateral STS, PCC, thalamus, right dlPFC, SFG, pgACC, and MTG. Although these regions have previously been implicated in metacognitive processing (Grimaldi et al., 2015; Hilgenstock et al., 2014; Middlebrooks & Sommer, 2012; Miyamoto et al., 2021; Molenberghs et al., 2016; Qiu et al., 2018; Vaccaro & Fleming, 2018; Wan et al., 2016; Yeon et al., 2020), our results indicate that they contribute to distinct metacognition related subprocesses.

A particularly notable dissociation emerged within the dACC (BA32), a region which has been repeatedly linked to metacognitive judgment (Fleming, Huijgen, et al., 2012; Morales et al., 2018; Qiu et al., 2018) and error monitoring (Fu et al., 2023). Our results revealed that both confidence estimation and reporting engaged the dACC, but in spatially distinct subregions (**Fig. 5A**). Although some overlap was observed in the right dACC at the original statistical threshold (**Fig. 5A**), increasing the threshold (*p* < 0.0002) markedly reduced the overlap and revealed a clear dorsal–ventral segregation in both hemispheres (**Fig. 5C**). Confidence estimation preferentially engaged a more dorsal subregion (dACC-d, cluster-centroid MNI coordinates [X, Y, Z] = [-8.8, 30.4, 33.5] for left hemisphere, and [8.6, 30.1, 37.5] for right hemisphere), whereas confidence reporting preferentially recruited a more ventral subregion (dACC-v, cluster-centroid MNI coordinates [X, Y, Z] = [-10.5, 30.3, 22.8] for left hemisphere, and [10.6, 28.4, 27.4] for right hemisphere) (**Fig. 5C**). The time courses analyses of raw BOLD signal further supported this dissociation: dACC-d exhibited elevated activity approximately 6 seconds after the primary response but not after the second response, whereas dACC-v showed higher activity approximately 6 seconds after the second response but not after the primary response (**Fig. 5C**). Given this anatomical and temporal dissociation, we next examined whether the two dACC subregions differed in their functional connectivity profiles. Whole-brain functional connectivity analyses revealed distinct connectivity patterns (**Supplementary Fig. 7**). The dACC-d showed strong connectivity with AIC, alPFC, middle frontal gyrus (MFG), PMC, inferior parietal lobule, PCC, and dorsal part of dACC (**Supplementary Fig. 7A**), whereas dACC-v exhibited strong connectivity with MFG, SMA, PCC, VOC, and ventral part of dACC (**Supplementary Fig. 7B**). Similar connectivity patterns have also been observed in the resting state (Jin et al., 2018), supporting that these dACC subregions may subserve distinct functional roles.

## Discussion

The present study sought to disentangle the neural substrates underlying three distinct phases of metacognition—confidence estimation, maintenance, and reporting—in order to more precisely characterize the neural mechanisms supporting metacognitive processing. To achieve this, we developed an experimental paradigm that temporally separated these phases while carefully controlling for primary task performance, working memory, as well as motor preparation and execution. This design revealed different brain networks for each metacognitive phase, as evidenced by high Dice dissimilarity indices across phases. Together, these findings validate the paradigm’s effectiveness in isolating phase-specific neural substrates and provide a more fine-grained account underlying the functional architecture of metacognition.

### Temporal locus of confidence estimation

A central question raised by our paradigm is whether the confidence estimations were generated during the primary task phase, rather than during the delay or reporting phases. This issue directly relates to a longstanding debate in the metacognition literature concerning the temporal locus of confidence computation. Broadly, two theoretical frameworks have been proposed: post-decisional (or ‘serial’) theories and online (or parallel) theories. The post-decisional theory posits that confidence is computed after the primary decision has been committed, relying on continued evidence accumulation, residual sensory signals, or heuristics such as decision time (Moran et al., 2015; Pleskac & Busemeyer, 2010; Resulaj et al., 2009; Yu et al., 2015). Empirical support for post-decisional contributions includes change-of-mind phenomena and continued accumulation after response that predicts confidence and revisions (Murphy et al., 2015; Resulaj et al., 2009). In contrast, the online or parallel theory proposes that confidence is generated concurrently with the decision process itself, drawing from the same accumulating evidence without requiring a distinct post-decisional stage (Dotan et al., 2018; Gherman & Philiastides, 2018; Kepecs et al., 2008; Kiani & Shadlen, 2009; van den Berg, Anandalingam, et al., 2016; Vivar-Lazo & Fetsch, 2025; Yeung & Summerfield, 2012). Our findings align more closely with this online/parallel perspective.

First, prior studies have shown that requiring a confidence estimation reliably prolongs primary decision time (Baranski & Petrusic, 2001; Double & Birney, 2024; Lei et al., 2020; Li et al., 2024; Petrusic & Baranski, 2003). In line with this, we observed significantly longer primary response times in the MCB compared with the DSB (**Fig. 1F**). Importantly, this prolongation was not uniform across trials, but was driven primarily by low-confidence (low-bet) trials (**Fig. 1F**). Furthermore, at medium difficulty, the magnitude of response-time prolongation for low-bet trials positively correlated with metacognitive sensitivity (**Fig. 1G**), whereas no corresponding relationship was observed with perceptual sensitivity (**Fig. 1H**). This pattern indicates that the additional time cost reflects metacognitive processing rather than primary task difficulty. Second, during the primary task phase in MCB, we identified neural signatures directly related to metacognitive ability. Activity differences during this phase in the alPFC (in the left hemisphere) between good and poor metacognitive trials were significantly correlated with metacognitive sensitivity (**Fig. 2D**). Taken together, these behavioral and neural findings indicate that the confidence-related computations were already underway during the primary task phase.

Importantly, our results do not exclude post-decisional contributions to confidence. Even if confidence is initially derived from an online decision variable, it may be further refined or updated after the choice is made (Moran et al., 2015; Pleskac & Busemeyer, 2010; Yu et al., 2015). However, because perceptual traces are strongly time-limited (Coltheart, 1980; Sligte et al., 2008), stimulus-related sensory information was no longer available at the time of confidence reporting (8 seconds after the primary response) in our paradigm. This constraint is indeed reflected in the reaction time of confidence reporting (RT_cr_). Post-decisional accounts predict that the time to report confidence should negatively correlate with confidence level (Baranski & Petrusic, 2001; Hilgenstock et al., 2014; Moran et al., 2015; Pleskac & Busemeyer, 2010), task difficulty (Moran et al., 2015), and primary-task accuracy (Moran et al., 2015; Pleskac & Busemeyer, 2010). Moreover, RT_cr_ is found to show an interaction between difficulty and accuracy, such that RT_cr_ increases with difficulty for correct trials and decreases with difficulty for error trials (Moran et al., 2015). In contrast, in our data, the RT_cr_ did not correlate with task difficulty or primary-task accuracy. And we observed no interaction between difficulty and accuracy. Although the RT_cr_ was inversely related to confidence level (**Supplementary Fig. 2A**), this effect may instead reflect features of the task design, such as the fixed stimulus-response mapping: the high-bet option was always associated with the color of the central fixation cue, which may have facilitated faster responses on high-bet trials independently of confidence. Overall, the RT_cr_ in our paradigm did not exhibit the typical empirical properties as predicted by the post-decisional theory. Furthermore, we did not find reporting-phase neural activity that correlated with metacognitive ability. Taken together, these observations suggest that, in our design, confidence estimations are not primarily carried out during the reporting phase.

It remains possible that confidence estimation continues briefly into the early delay phase. While this possibility is difficult to assess behaviorally, our analyses focused on the midpoint of the delay period (4 s after the primary decision), a strategy commonly used to isolate maintenance-related activity (Sreenivasan & D’Esposito, 2019; Zarahn et al., 1997). By this time, the sensory information is expected to have decayed substantially (Coltheart, 1980; Sligte et al., 2008). Accordingly, the sustained activity observed during the delay phase is more likely to reflect the maintenance of confidence representations than ongoing confidence computation. Consistent with this interpretation, maintenance-phase activity did not correlate with individual differences in metacognitive ability.

Collectively, these results indicate that, in our paradigm, confidence estimates are likely generated during the primary task phase through online mechanisms, with minimal evidence for substantial post-decisional computation during later phases.

### Neural substrates of confidence estimation

Against this theoretical backdrop, our paradigm enables a more precise characterization of the neural implementation of a metacognitive monitoring system. Our findings reveal that this metacognitive monitoring system engages alPFC (Miyamoto et al., 2021; Qiu et al., 2018; Wan et al., 2016), SFG (Middlebrooks & Sommer, 2012), dlPFC (Grimaldi et al., 2015; Shekhar & Rahnev, 2018; Vaccaro & Fleming, 2018), AIC/IFG (Vaccaro & Fleming, 2018) (C. Liu et al., 2024; Morales et al., 2018; Qiu et al., 2018), dACC (Fleming, Huijgen, et al., 2012; C. Liu et al., 2024; Qiu et al., 2018; Su et al., 2022; Vaccaro & Fleming, 2018), parietal cortex (Kiani & Shadlen, 2009), striatum (Hebart et al., 2016; Vaccaro & Fleming, 2018), and visual cortex (Molenberghs et al., 2016; Qiu et al., 2018). These regions were partially reported in previous studies, while our method exhibited a more comprehensive brain network. Among these regions, the left alPFC exhibited particularly robust metacognition-related activity, with greater activation during good than poor metacognitive trials (**Fig. 2C**). Intriguingly, the difference in alPFC activity between good and poor metacognitive trials showed a significant negative monotonic association with metacognitive sensitivity. Individuals with lower metacognitive sensitivity – those less able to discriminate correct from incorrect decisions – exhibited larger alPFC activity differences (**Fig. 2D**). This pattern suggests that participants with weaker metacognitive ability may require stronger or more effortful recruitment of alPFC to achieve accurate self-evaluation, whereas those with higher metacognitive sensitivity may rely on more efficient prefrontal engagement. This interpretation is consistent with evidence that the alPFC is engaged in evaluating internally generated information, rather than externally derived evidence (Miyamoto et al., 2026; Miyamoto et al., 2021). Within this framework, the alPFC may support higher-order self-evaluative computations that transform decision-related signals into explicit confidence estimates. In conjunction with AIC, dACC, SFG, inferior parietal cortex and allied regions, the alPFC appears to form part of a distributed fronto-insular-parietal metacognitive circuit that computes confidence online during decision formation.

### Distinguishing confidence level from metacognitive judgment

Much prior work has sought to identify the neural substrates of metacognition by finding the neural signal showing differences between different confidence levels (Faivre et al., 2018; Gherman & Philiastides, 2018; Kiani & Shadlen, 2009; Middlebrooks & Sommer, 2012; Miyamoto et al., 2017; Pereira et al., 2020). However, confidence level *per se* may not directly index metacognitive ability (Fleming & Lau, 2014). Confidence level can be considered as the outcome of metacognitive judgement, rather than the computation itself. It reflects an explicit readout of uncertainty arising from multiple processing stages, including sensory encoding, evidence accumulation, and response selection (Ma & Jazayeri, 2014; Walker et al., 2023). By contrast, metacognitive judgment is the computational process – evaluating internal decision uncertainty and converting it into an explicit confidence estimate (Fleming, 2023; Miyamoto et al., 2021). The quality of the computation can be reflected by metacognitive performance (e.g., good or poor metacognitive trials) and quantified using multiple measures (Fleming & Lau, 2014). Our findings suggest a neural dissociation between these two components. Regions whose activity scaled with confidence level during the confidence estimation phase were primarily located in the visual occipital cortex and striatum (**Fig. 2B**), consistent with previous studies (Boundy-Singer et al., 2025; Gherman & Philiastides, 2018; Mazor et al., 2020; Molenberghs et al., 2016; Qiu et al., 2018). In contrast, regions specifically associated with metacognitive judgement were located in alPFC (**Fig. 2C**). A similar distinction has been reported in recent work (Y. Liu et al., 2024). Critically, activity in the confidence-level–related regions did not correlate with individual differences in metacognitive ability, whereas activity in metacognitive-judgment regions did (**Fig. 2D**). These findings suggest that neural signals tracking confidence magnitude are dissociable from those supporting metacognitive sensitivity. They underscore that it is the neural activity associated with metacognitive judgement, rather than confidence level *per se*, that reflects individual differences in metacognitive sensitivity. More broadly, these results caution against equating confidence-level contrasts with the neural substrates of metacognition itself.

### Neural substrates of confidence maintenance

By isolating the midpoint of the delay, our paradigm reliably captured a brain network specifically associated with confidence maintenance, distinct from the networks engaged during confidence estimation and reporting. Crucially, unlike the primary task phase, activity within this maintenance network did not differ between good and poor metacognitive trials and did not correlate with metacognitive sensitivity. These observations suggest that this phase primarily reflects the retention of an already computed confidence estimate rather than its active computation.

The network associated with confidence maintenance primarily encompassed bilateral AIC, thalamus, left SMA, PMC, IFG, SMG, AG, STS, alPFC (**Fig. 3A**). This strongly left-lateralized pattern closely resembles networks implicated in verbal working memory (Buchsbaum et al., 2005; Chein et al., 2003; Daniel et al., 2016; Emch et al., 2019; Smith & Jonides, 1997). Several features of this network support the interpretation that confidence is maintained in a verbalized or semantic format. Regions classically involved in speech production and internal articulation, particularly left IFG, PMC and SMA, were robustly engaged. These regions are commonly recruited when information is retained through internal verbal labeling or rehearsal, even in the absence of overt speech (Buchsbaum & D’Esposito, 2019; Buchsbaum et al., 2005; Chein et al., 2003; Emch et al., 2019; Marvel et al., 2019; Smith & Jonides, 1997). In parallel, inferior parietal and temporal regions such as SMG and mid-STS, which were frequently implicated in phonological and semantic aspects of verbal working memory (Buchsbaum & D’Esposito, 2008; Buchsbaum et al., 2005; Paulesu et al., 1993), were also recruited. Notably, mid-STS were selectively engaged during confidence maintenance relative to visual item maintenance (**Fig. 3**). This selectivity suggests that these regions support the sustained representation of confidence content rather than generic working memory processes.

In addition, confidence maintenance recruited alPFC, a region consistently implicated in metacognitive evaluation and monitoring of internally generated information (Miyamoto et al., 2021; Qiu et al., 2018), and identified as central to confidence computation in the present study (**Fig. 2**). Its specific engagement during delay implies its role in sustaining the computed confidence estimates. Taken together, these findings suggest that once confidence is computed, it is transformed into a categorical or semantic representation (e.g., “high” or “low” confidence) and maintained via a verbal working-memory-like system. This transformation may enable confidence to be preserved across temporal gaps and flexibly integrated into subsequent behavioral outputs such as wagering.

### Neural substrates of confidence reporting

Confidence reporting entails multiple component processes, such as retrieval of the previously computed confidence estimate, transformation of internal confidence states into explicit behavioral responses, and metacognitive control (Bang et al., 2020; Fleming, 2023). In many prior studies, neural correlates of confidence reporting have been conflated with those supporting confidence estimation (Baird et al., 2013; Fleming, Huijgen, et al., 2012; Mazor et al., 2020; McCurdy et al., 2013; Zizlsperger et al., 2014). Our paradigm, by temporally separating these stages, suggested that confidence reporting recruits a partially overlapping yet dissociable neural network relative to confidence estimation (**Fig. 4** and **5**). Specifically, confidence reporting engaged a distributed set of regions, including the SFG, IFG, orbitofrontal cortex, dlPFC in the prefrontal cortex, the STS and MTG in the temporal cortex, as well as the dACC-v, pgACC, PCC, and the thalamus. While these regions have been broadly implicated in metacognitive functions (Bang et al., 2020; Grimaldi et al., 2015; Hilgenstock et al., 2014; Middlebrooks & Sommer, 2012; Miyamoto et al., 2021; Molenberghs et al., 2016; Qiu et al., 2018; Vaccaro & Fleming, 2018; Wan et al., 2016; Yeon et al., 2020), our paradigm refines their functional interpretation by localizing their activity to the act of reporting confidence rather than to its estimation.

Notably, neural activity related to metacognitive performance was also found during the reporting phase, but in a manner different from that seen during the estimation phase. Poor metacognitive trials (IH and CL) elicited greater activity in the IFG (**Fig. 4C**). In our task design, confidence reporting was closely followed by payoff feedback. Consequently, trials involving poor metacognitive performance likely generated larger mismatches between expected and actual outcomes, giving rise to prediction error signals. Such mismatches may recruit metacognitive control mechanisms to change their mind and adjust future behavior. The engagement of these regions is consistent with their suggested roles in prediction error processing (Garrison et al., 2013) and metacontrol (Qiu et al., 2018; Stone et al., 2022; Su et al., 2022).

### Anterior insular cortex as a hub for metacognition

Although the three metacognitive phases were underpinned by distributed neural regions, their consistent overlap in the AIC highlights this region as a core hub for metacognitive processing (**Fig. 5A** and **B**). The AIC has been implicated in integrating interoceptive, cognitive, and affective information to support awareness and subjective experience. Its engagement across confidence estimation, maintenance, and reporting aligns well with its established roles in awareness (Craig, 2009; Menon, 2024), metacognitive judgment (Morales et al., 2018; Qiu et al., 2018) and error monitoring (Menon, 2024; Ullsperger et al., 2010), working memory (Christophel et al., 2017; Daniel et al., 2016; Menon, 2024; Yaple et al., 2019), and cognitive control(Menon, 2024). The observed convergence implicates the AIC as an integrative node that may transform internal performance signals into subjective confidence.

### Functional subdivision of dorsal anterior cingulate cortex

Several previous studies have demonstrated that the dorsal anterior cingulate cortex (dACC) contributes to metacognitive judgment and metacontrol (Desender et al., 2016; Fleck et al., 2006; Fleming, Huijgen, et al., 2012; Morales et al., 2018; Pereira et al., 2020; Qiu et al., 2018; Su et al., 2022). Consistent with this literature, we observed the dACC engagement during both confidence estimation (**Fig. 2A**) and confidence reporting (**Fig. 4A**). Crucially, however, our results reveal a functional subdivision within this region: the dorsal and ventral subdivisions of the dACC were differentially recruited across metacognitive phases. Specifically, the dorsal subdivision (dACC-d) was preferentially activated during confidence estimation, whereas the ventral subdivision (dACC-v) was more active during confidence reporting (**Fig. 5C**). This dissociation was further supported by their distinct whole-brain connectivity patterns during the metacognitive task (**Supplementary Fig. 7**). The dACC-d showed strong coupling with the alPFC, inferior parietal lobule, AIC and dorsal part of dACC (**Supplementary Fig. 7A)**, which are the regions related to confidence estimation (**Fig. 2A**). In contrast, the dACC-v exhibited strong connections with the rostral MFG, SMA, PCC, and ventral part of dACC (**Supplementary Fig. 7B)**. Anatomically, what is commonly referred to as the dACC corresponds to the anterior portion of the midcingulate cortex (aMCC) in Vogt’s parcellation (Heilbronner & Hayden, 2016; Vogt, 2019). The dorsal and ventral parts of the aMCC approximately correspond to our dACC-d and dACC-v, respectively. Remarkably, the metacognition-related connectivity patterns observed here mirror their intrinsic connectivity maps reported at resting state (Jin et al., 2018), suggesting that this functional dissociation reflects the region’s underlying organizational architecture rather than just task-specific effects. Moreover, dACC-v activity was stronger when participants reported high confidence than when they reported low confidence (**Fig. 4B**). Given its strong functional connectivity with the SMA, this pattern suggests that dACC-v may help translate internal confidence states into overt actions—potentially via motor preparation or categorical selection of confidence levels. Consistent with this view, a Neurosynth meta-analysis has shown that fear preferentially activates ventral aMCC (Yarkoni et al., 2011), and fear has been proposed as a premotor pain signal that engages avoidance-related motor systems(Vogt, 2019). Thus, ventral aMCC/dACC-v appears well positioned to link internal evaluative states to motor output, in line with our interpretation that it contributes to transforming confidence into explicit behavioral reports. Although the dACC/aMCC has often been treated as a unitary functional structure, it has been implicated in a remarkably wide range of functions (Bush, 2009; Clairis & Lopez-Persem, 2023; Heilbronner & Hayden, 2016; Vogt, 2019). Our findings highlight the importance of considering its internal organization. Specifically, the dorsal subdivision appears to support metacognitive monitoring, whereas the ventral subdivision contributes to translating internal confidence into explicit reports and to signaling prediction errors that may guide adaptive metacontrol.

## Limitations

We enlist a few limitations of the presented study. First, although our temporally structured paradigm was designed to dissociate confidence estimation, maintenance, and reporting, we cannot completely rule out the possibility that confidence estimation continued briefly into the early delay period. While our analyses targeted the midpoint of the delay to mitigate this concern, a direct behavioral or physiological measure during this interval which would allow us to determine precisely when confidence estimation ended and confidence maintenance began is lacking. Future studies that can detect the precise temporal boundary between confidence estimation and maintenance will be important for further refining the temporal structure of metacognition. Second, during the reporting phase, the high-bet option was consistently linked to the color of the central fixation cue, which may have contributed to faster reaction times for high-bet trials independently of confidence. Third, given that the reporting phase involved overt motor responses, the measured reaction time likely combined decisional and motoric components, which could not be fully dissociated in the present design. Future work that balances response mappings and dissociates confidence reporting from motor components in the reaction time will help clarify the temporal property of confidence reporting.

## Conclusion

In summary, we developed an experimental paradigm that enabled the temporal dissociation of distinct metacognitive processes – confidence estimation, maintenance, and reporting – while carefully controlling for confounding cognitive processes. This approach revealed distinct yet partially overlapping neural networks associated with each phase, demonstrating that metacognition is not a unitary process but rather comprises temporally and functionally separable components. Together, these results advance our understanding of the neural architecture of metacognition and provide a new framework for future investigations of metacognition.

## Materials and methods

### Participants

Forty-six participants (aged 18–35 years, mean ± SD: 24.77 ± 3.62; 30 females) with no history of psychiatric or neurological illness, were recruited for a psychophysical experiment. Among these thirty participants were admitted in the fMRI experiment (for details about the criterion, see section fMRI experiment below); two withdrew during scanning, one was excluded because of poor image quality, resulting in a final sample of 27 (mean age 24.41 ± 2.19; 18 females, see section “fMRI experiment”). No significant gender difference was observed in either group (*p* = 0.0579 for the psychophysical group; *p* = 0.0833 for the fMRI group, chi-square tests). All participants were recruited from Chinese Academy of Sciences institutes and universities in Shanghai, had normal or corrected-to-normal vision (logMAR (logarithm of the minimum angle of resolution) 4.9–5.0), were right-handed, and were unaware of the study’s purpose. The fMRI protocol received approval from the Biomedical Research Ethics Committee at the Center for Excellence in Brain Science and Intelligence Technology, Chinese Academy of Sciences (protocol number. CEBSIT-2023042). Participants provided written informed consent in accordance with institutional guidelines and the Declaration of Helsinki. Compensation was provided at a rate of 1 yuan/minute for the psychophysical experiment and 2 yuan/minute for the fMRI experiment, along with a performance-based bonus ranging from 0 to 30 yuan. Bonus payments were determined according to the participants’ rank based on the following metric – average income per trial. After determining the rank, bonus was computed according to the formula: B = 30*(N-R)/(N-1), where B denotes the bonus, N is the total number, and R indicates the participant’s rank.

### Psychophysical experiment

The psychophysical experiment was conducted at the psychophysical platform in Center for Excellence in Brain Science and Intelligence Technology. Stimuli were presented on a 24-inch monitor (Dell, 1920×1080, 60Hz) positioned 57 cm from the participants, with eye position tracked at 1k Hz using an Eyelink 1000 Plus eye tracker (SR Research Ltd.). The paradigm was programmed using MonkeyLogic (v2.0)(Hwang et al., 2019) in MATLAB (2020a, MathWorks, Inc.). The psychophysical experiment was conducted to screen participants and calibrate stimulus coherences used in the subsequent fMRI study. In the following section, we describe the psychophysical task which the subjects participated in for screening them.

### Experimental paradigm (psychophysical experiment)

The paradigm consisted of two block types: metacognition block and delayed-(non)match-to-sample block, abbreviated as MCB and DSB, respectively. In each session, two blocks of each type were presented arranged as a fixed sequence: DSB-MCB-DSB-MCB. Each trial in the blocks consisted of two sequential tasks. The first task was a random-dot-motion (RDM) direction discrimination task, which is common to both blocks. The second task was a wagering task in MCB and a delayed-(non)match-to-sample task in DSB. These tasks closely resembled that in the fMRI experiment, which would be described in the following section of “fMRI experiment”. The details of the task used for the psychophysical experiment are described in the supplementary materials. Here we briefly describe the main differences across the tasks between psychophysical and fMRI experiments. They were as follows: (1) Participants responded by making an eye movement in the psychophysical experiment, while they responded by pressing buttons during the fMRI experiment. (2) The delay period was shorter during the psychophysical experiment, ranging from 1.5 to 2.5 seconds. (3) In the psychophysical experiment, missed trials (e.g. where the subjects failed to respond within the stipulated time period, or blinked during the whole trial) were repeated at the end of the block in order to guarantee that each participant completed the same number of trials.

The experiment consisted of two runs, each containing five coherence levels. In the first run, the coherence levels were fixed at 4%, 8%, 16%, 32%, and 64%. Each coherence level comprised eight trials, with four trials for each motion direction. In the second run, the five coherence levels were selected from 0%, 2%, 4%, 8%, 16%, 32%, and 64% based on each participant’s performance in the first run. This adaptive procedure was designed to ensure that the highest and lowest coherence levels corresponded to approximately 100% and 50% accuracy, respectively, thereby spanning each participant’s performance range from the easiest to the most difficult trials. The coherence was matched for the two block types. And the trials with different coherences were randomly distributed across the two repeats of the same block type.

### fMRI experiment

#### Participants

In the psychophysical experiment, we noted that a subset of participants exhibited a pronounced bias for high or low bets, frequently choosing one of the two options regardless of coherence level or primary-task accuracy. In order to avoid this bias in the imaging sample, we ensured that the candidates for the fMRI experiment would fulfill the following screening criteria. For each participant, we fitted two psychometric functions describing the proportion of high-bet choices as a function of (1) coherence level (**Supplementary Fig. 8A**) and (2) primary-task accuracy at each coherence (**Supplementary Fig. 8B**). Participants were eligible for the fMRI experiment, if their psychometric data based on the fitting met the following two criteria: (1) there was a coherence level (between 1 and 100) on the psychometric function where the subject displayed equal probability of high or low bets (corresponding to 0.5 in **Supplementary Fig. 8A**); and (2) when the primary-task accuracy was 50%, the high-bet probability should not be higher than 0.5 (**Supplementary Fig. 8B**). That is, the participant should not be overconfident. Thirty participants met these criteria. Seventeen of them were scanned with a 32-channel phased-array head coil on a Siemens Tim Trio 3T scanner and 13 on a Siemens Prisma 3T scanner (Siemens, Erlangen, Germany). Data from three participants was excluded: two due to early termination and one due to poor image quality. As a result, 27 participants (aged 19–28 years, mean ± SD: 24.41 ± 2.19; 18 females) were included for the following analysis.

Stimuli for the fMRI study were projected onto a translucent screen mounted on the rear opening of the bore of the MRI scanner, positioned 90 cm from participants’ eyes using two customized MRI-compatible projectors from Sinorad Medical Electronic Co., Ltd (Shenzhen, China). Two projector setups were used: one for 17 participants (the diagonal size: 40 cm; resolution: 1920×1080; refresh rate: 60 Hz), and the other for 13 participants (the diagonal size: 46 cm, resolution: 1920×1080; refresh rate: 60 Hz). The experimental paradigm was programmed using MonkeyLogic (v2.0) in MATLAB (2020a).

### Experimental paradigm (fMRI experiment)

Each run included four blocks: two MCBs and two DSBs, with block order randomized and counterbalanced (**Fig.1A**). Each block included 8 trials. And each trial consisted of two tasks. The first task was a random-dot-motion direction discrimination task which is common to both blocks. The second task was a wagering task in MCB and a delayed-(non)match-to-sample task in DSB. There was a delay period between the two tasks during MCB. Following the report of the subject in the second task, feedback was provided to the subjects (described in detail later). Following this, a central yellow dot (0.3°) appeared for a variable duration. This was done to standardize trial duration to 16.25 seconds for all subjects. This helped in accounting for the variable reaction times in the first and second tasks, while keeping each trial length the same across subjects. The average duration of the appearance of the yellow dot was 6.09 ± 0.35 seconds, ranging from 3.94 to 7 seconds. Further, a yellow fixation dot (0.3°) also appeared for 6 seconds before the first trial and 5 seconds after the last trial.

### Random-dot-motion (RDM) direction discrimination task

Each trial began with two red dots (0.2 degrees of visual angle ( ° )), presented 8° to the left and right of a centrally presented yellow dot (0.3°). This instructed the participants to look at the yellow dot. After a 0.5 second delay, a random-dot kinematogram with 100 white dots (0.15° per dot) appeared within a circular aperture of 5° radius. A subset of dots moved coherently either leftward or rightward (speed = 6°/s). The coherent motion was implemented utilizing three interleaved sets of dot patterns presented sequentially across three frames. The dot pattern of each set was updated according to the specified speed upon its next appearance (e.g., the first set on the 4th frame ). The position of the remaining dots was randomly updated on every frame. Participants were required to indicate the perceived direction of motion by pressing a button within 2 seconds. This is referred to as the primary response. The motion stimulus disappeared immediately after the response or after the response deadline (2 seconds). In MCB, participants were additionally instructed to generate a confidence estimate about the correctness of their primary response and to maintain this confidence estimate during the subsequent delay.

### Wagering task in MCB

Following the RDM task, a red square (0.6°) appeared for 8 seconds, during which participants retained their confidence estimate. Subsequently, two betting symbols (2°) - a magenta triangle and a yellow cross - appeared at an eccentricity of 8° to the left and right of the central square. At the same time, the central square changed color to either magenta or yellow. The symbol whose color matched the central square indicated the high-bet option, whereas the other symbol indicated the low-bet option. The spatial positions (left/right) of the high- and low-bet options were randomized across trials. Participants reported their bet within 3 seconds by pressing a button. Once the button was pressed, the unchosen option and central square disappeared, while the chosen option remained on the screen for 0.3 seconds. A numerical score (font height 2.5°) was then displayed at the center of the screen for 0.5 s. High-bet choices earned +4 or –1 point following correct or incorrect primary responses, respectively, whereas low-bet choices earned +3 or +1 points. Participants were instructed to maximize their total score. Under this payoff structure, the optimal strategy is to place a high bet when confident that the primary decision is correct and a low bet when uncertain, allowing the wagering task to serve as an indirect measure of trial-by-trial confidence.

### delayed-(non)match-to-sample task in DSB

Following the RDM task, one of the two symbols used in the wagering task (the magenta triangle or the yellow cross) was presented for 0.4 s as the sample stimulus. An 8-s delay then followed, during which a central red square (0.6°) was displayed and participants were required to maintain the sample in working memory. At the end of this delay, the two symbols reappeared in the same configuration as in the wagering task, while the central square changed into either a filled or an open green square. Participants reported their memory of the sample by selecting one of the symbols via button press within 3 seconds. A filled square instructed participants to choose the symbol matching the sample, whereas an open square instructed them to choose the nonmatching symbol. Once a response was made, the unchosen option and central square disappeared, and the chosen option remained for 0.3 s as feedback. A score of this trial was then presented for 0.5 s. In the DSB, the RDM and delayed-(non)match-to-sample tasks were independent, and points were awarded separately for each: correct responses in each task earned +2 points and incorrect responses earned 0 points.

In the DSB, the RDM stimulus disappeared immediately after participants made their primary response, and the sample stimulus was presented without delay. This design was intended to interrupt any potential ongoing post-decisional processing related to confidence estimation, despite participants not being instructed to evaluate their confidence. Consequently, confidence-related neural activity was expected to be substantially reduced during the DSB relative to the MCB.

In order to ensure that the participants remember either confidence in the MCB or the visual sample in the DSB rather than planning a motor response or target identity, we introduced a rule-based mapping between the presented cue (a central square) and response options. In the MCB, the color of the central square indicated which symbol corresponded to the high bet option, whereas in the DSB it determined whether the correct response was a match or non-match. Further, we instructed the participants to respond as quickly as possible. Additionally, if no response was made in either task, a message (“Phase 1 No response” or “Phase 2 No response”) appeared at the end of the trial. But the trials with missed responses would not be repeated, preserving consistent run length. We collected 10 runs from each participant. One participant completed 11 runs due to a recording error. On the day of the fMRI experiment, participants first performed practice trials outside the scanner so that they felt comfortable with the task before proceeding to the formal experiments.

One goal of the fMRI experiment was to obtain sufficient numbers of trials spanning three difficulty ranges—hard (accuracy <60%), medium (60–80%), and easy (>80%)—while maintaining a balanced trial distribution across these ranges as much as possible. The motion coherence levels were initially intended to be derived directly from the preceding psychophysical session. However, during the early stage of data collection, it was observed that participants performed worse during fMRI than during psychophysical testing. This was likely because of differences in the experimental environment and scanner-related factors. We therefore used an adaptive procedure. The adaptive procedure was constrained by the task design. Each coherence level had to be presented in at least four trials to accommodate all combinations of motion direction and response-option position. Since each block type contained 16 trials per run, a maximum of four coherence levels could be tested within a single run. For the first fMRI run, each participant was assigned an individualized set of coherence levels selected from 2%, 4%, 8%, 12%, 16%, 25%, 32%, 50%, and 64%. The selection was guided by the participant’s 75%-accuracy threshold estimated during psychophysical testing (coherence: mean ± SD = 13.80 ± 15.30%) and was intended only to provide a coarse estimate of performance in the MRI environment. Under the earlier protocol (n = 17), three coherence levels spanning a broad range of task difficulty were tested in the first of ten runs. Under the later protocol (n = 13), four coherence levels were tested, allowing denser sampling around the psychophysically estimated 75%-accuracy threshold and a more precise characterization of initial in-scanner performance. After the first run, coherence levels were adjusted across subsequent runs based on each participant’s accumulated accuracy and trial counts within each difficulty range. These adjustments were guided by the experimenter. For the first 11 participants, a coherence level was generally retained once its accumulated accuracy fell within the intended difficulty range. However, performance at a given coherence level could fluctuate across runs, such that a coherence level which initially satisfied the criterion might subsequently fall outside the intended range. When such changes occurred late in the experiment, there were limited opportunities to identify an alternative coherence level and collect sufficient trials. To address this limitation, we refined the procedure for subsequent participants by sampling multiple coherence levels within each difficulty range, even when the accuracy associated with the current coherence remained within the intended range. This modification was intended to accommodate across-run fluctuations in performance and reduce the risk of obtaining insufficient trials within a particular difficulty category.

Nevertheless, balancing trial numbers across difficulty levels during data acquisition remained challenging for two reasons. First, accuracy at a given coherence level fluctuated across runs, making estimates based on only one or two runs relatively unreliable. Second, performance was not always a monotonic function of coherence: in some participants (N =2), accuracy at a higher coherence was lower than that at a lower coherence level (**Supplementary Fig. 1E**). Thus, the adaptive procedure provided only an approximate means of sampling trials across the intended difficulty ranges. To address these limitations, task difficulty was defined based on each participant’s psychometric performance, rather than directly on the coherence levels selected during data acquisition. Specifically, we fitted a psychometric function relating accuracy across the different motion coherences utilized for each participant and subsequently classified trials into hard, medium, or easy difficulty levels, as described below. This approach provided a common performance-based task difficulty across participants, while accommodating individual differences in perceptual sensitivity, fluctuations in coherence-specific accuracy, and variations in the coherence levels sampled during fMRI.

### Behavioral analysis

To define the difficulty level, we fitted a psychometric function relating accuracy in the RDM task to motion coherence using data from the metacognition blocks. Data aggregated for each subject were fitted as follows:

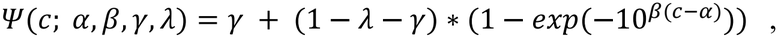

where Ψ represents the accuracy, *c* refers to the stimulus coherence level, *γ* and 1-*λ* correspond to the lower and upper asymptote of the psychometric function, respectively. The lower asymptote corresponded to the guess rate (*γ*) that was set to 0.5 (i.e., chance level given the two-alternative forced choice task), and the upper asymptote was assumed to be governed by an maximumal attention-lapse rate (*λ*) of 0.02 (i.e., upper asymptote was assumed to be 0.98 performance level). Fitting was performed using a binomial maximum-likelihood psychometric model implemented in the Palamedes Toolbox (Daniel & Dinstein, 2021; Prins & Kingdom, 2018). Based on the fitted function, we classified coherence levels into three difficulty levels: hard, medium, and easy (**Supplementary Fig. 1A**). In order to define these categories, we first set two accuracy thresholds (60% and 80%). The corresponding lower and upper coherence thresholds were then determined from the fitted psychometric curve. Coherence values tested below this lower coherence threshold were classified as hard level, whereas those above the upper coherence threshold were classified as easy level. The remaining coherences were categorized as medium level. Trial counts for each difficulty level and for each trial type are summarized in **Supplementary Fig. 1C** and **D**.

While this criterion provided the balanced distribution across difficulty levels, data from six subjects missed certain trial types or a difficulty level (**Supplementary Fig. 1C** and **D**). Specifically, two participants lacked trials in either the medium or easy difficulty level (**Supplementary Fig. 1D** and **E**). In addition, three participants had no incorrect-high-bet (IH) trials and one participant had no incorrect-low-bet (IL) trials at the medium difficulty level (**Supplementary Fig. 1D**). These six participants were therefore excluded from the following fMRI GLM1 analyses, which required (1) data across all the three difficulty levels and (2) all four trial types (CH, CL, IH, and IL) at the medium difficulty level.

After determining trial distribution based on task difficulty, several behavior measures were characterized at each difficulty level, including accuracy in the RDM task, and the delayed-(non)match-to-sample task, bet distributions, and the reaction times (RTs) for the primary and secondary responses. For these analyses, all trials corresponding to different coherence values within the same difficulty level were pooled together.

Reaction times were defined as follows. The RT for the primary response (RT_pr_) was measured from the onset of the RDM to the button press indicating the decision. The RT for the second response was measured from the onset of the two choice options to the button press in the second task (either the wagering or delayed-(non)match-to-sample task). RT outliers (values outside mean ± 3 standard deviations (SD), computed separately for each subject and RT type) were excluded from further analyses. For computing the mean RTs for different behavioral categories (e.g., high-bet, low-bet, good metacognitive, poor metacognitive, or all trials), we first calculated the mean RT separately for each of the four basic trial types (CH, CL, IH, and IL) for each participant. We then averaged across the relevant combinations. For example, the mean RT for high-bet trials was defined as: *RT_high−bet_* = (*RT_CH_* + *RT_IH_*)/2, where *RT_CH_* and *RT_IH_* denote the mean RTs for CH and IH trials, respectively. We also computed the RT_pr_ difference (ΔRT) for each subject across the MCB and DSB by subtracting the mean RT_pr_ in the DSB from that in the MCB.

### Statistical analysis related to RTs

We conducted several statistical analyses for the two types of RTs (RT_pr_ and RT_cr_), as described in the main text and summarized in **Supplementary Table 9**. Because some participants lacked certain trial types, particularly at the easy level (e.g., three participants had no low-bet trials at easy difficulty), the number of subjects included in each analysis varied slightly. The exact number of participants contributing to each RT analysis is reported in **Supplementary Table 9**.

For the analysis of RT_cr_, we performed a three-way repeated-measures ANOVA to examine the effects of confidence level, task difficulty, and primary-task performance. Because some subjects lacked certain types of trials at some difficulty levels (see **Supplementary Fig. 1D**), only 7 of 27 subjects had all four trial types (CH, CL, IH, and IL) across all the three difficulty levels. Missing trial types were most prevalent at the easy difficulty level. Therefore, in the main ANOVA reported in the results section, we excluded the easy level, yielding 19 participants with complete data for all four trial types at the hard and medium levels. For completeness, we also conducted the same three-way repeated measures ANOVA by including all three difficulty levels in the subset of 7 subjects with complete data. Notably, despite the substantially reduced sample size, the main effect of confidence level approached the conventional significance threshold (F(1, 6) = 5.60, p = 0.056), whereas no other main effects or interactions reached significance.

### fMRI data acquisition

Three-dimensional whole-brain high-resolution T1-weighted anatomical images were acquired for each participant using the Magnetization Prepared Rapid Acquisition Gradient Echo (MPRAGE) pulse sequence (repetition time (TR) = 2300 ms; echo time (TE) = 2.98 ms; inversion time = 900 ms; flip angle (FA) = 9°; field of view (FOV) = 240 × 256 × 192 mm; matrix = 240 × 256; voxel size = 1.0 × 1.0 × 1.0 mm^3^). Functional images were acquired using a multiband gradient-echo, echo-planar imaging (GE-EPI) sequence (multiband factor = 2, parallel imaging with GRAPPA = 2, TR = 1500 ms, TE = 30 ms, FA = 60°, FOV = 220 × 220 mm, matrix = 74 × 74, slice thickness = 3.0 mm; voxel size = 3.0 ×3.0 × 3.0 mm^3^; 46 slices oriented parallel to the AC-PC line covering the whole brain; 354 volumes per run).

### fMRI data analysis

Image preprocessing and analysis were performed using FreeSurfer V7.1.0 (http://surfer.nmr.mgh.harvard.edu/) and Matlab software (MathWorks, Inc.). Functional images underwent slice-timing correction, motion correction, and were aligned to each participant’s cortical surface. Individual cortical and subcortical images were then normalized to the fsaverage (the template brain) surface and MNI305 space, respectively. Functional data were smoothed with 6 mm full-width-at-half-maximum (FWHM) Gaussian kernel, and temporally high-pass filtered at 0.0128 Hz.

Subsequent analyses focused on 3 phases of paradigm: (1) the primary task phase, from the onset of random dots stimulus to the primary response; (2) the delay phase, operationalized as the midpoint of the delay; and (3) the reporting phase, from the onset of the two choice options to the second response. For the delay phase, we focused on the midpoint of the delay period in order to separate confidence maintenance from confidence estimation and reporting. This procedure is commonly used in the fMRI studies of working memory to improve independent estimates of delay-period activity (Sreenivasan & D’Esposito, 2019; Zarahn et al., 1997). These three phases were modeled as events in the general linear model for all the subsequent “univariate analysis”.

### Univariate analysis

Preprocessed images were analyzed using a general linear model (GLM). Regressors were modeled using boxcar functions convolved with a gamma function (δ = 2.25, τ = 1.25) and six motion correction parameters. Time points with large head motion (the absolute sum of six motion correction parameters > 0.7) were modeled as a regressor. On average, each run contained 5.2 ± 2.29 (mean ± SD) data points with large head motion. Group-level analysis for each contrast was performed using a mixed-effect analysis. Parameter estimated maps and residual variance maps from the first-level analysis were smoothed with a 5 mm FWHM Gaussian kernel. Group level contrast maps were projected onto the fsaverage surface.

We constructed three GLMs. GLM1(N= 21) was designed to identify the brain networks associated with each phase at each difficulty level (**Supplementary Fig. 3**). In addition, using trials at the medium difficulty level, this model was also used to characterize the regions related to confidence level and metacognitive performance (**Fig. 2B-D**, **Fig. 4B** and **C**, and **Supplementary Fig. 6**). GLM2 (N = 27) was designed to identify the brain networks associated with each phase after pooling the trials across difficulty levels (**Fig.2A**, **Fig. 3** and **Fig. 4A**). GLM3 (N= 27) was designed to estimate phase-specific beta weights for each trial. These trial-wise beta estimates were used in subsequent analyses of payoff-related activity and to construct functional connectivity maps of dACC subdivisions (**supplementary Fig. 7**).

In GLM1, the model contained 37 types of events listed in **Table 1**. Each phase in MCB contained 8 types of events: 2 (high bet and low bet) at the hard level, 4 (CH, CL, IH and IL) in the medium level, 1 (CH) in the easy level and 1 for remaining trials (miss trials and other trials in easy level). The primary task and delay phases in DSB contained 5 types of events: 2 (correct and incorrect) in the hard level, 2 in the medium level and 1 (correct) in the easy level. The reporting phase in the DSB contained a single event type, that is the delayed-(non)match-to-sample task at each difficulty level. At the hard level, we pooled CH and IH trials, as were CL and IL trials due to sparse counts of CH and IH trials in some participants. At the easy level, CH trials dominated; therefore, the remaining trial types (CL, IH, and IL), as well as missed trials, were pooled as a single regressor. Missed trials were defined as trials without a response for the primary and/or the second task. If no missed trials occurred, the first trial with correct performance in the RDM task in the DSB was treated as a pseudo-missed trial. Because this model required all the three difficult levels and four types of trials in the middle level, six participants were excluded (two lacked one difficulty level and four lacked one trial type at the medium level; **Supplementary Fig. 1D**). Event onsets and durations were defined according to the task phases described previously. For missed trials, the primary task and reporting phase durations were set to 2 and 3 seconds, respectively. Regressors were modeled separately for each run.

**Table 1.**
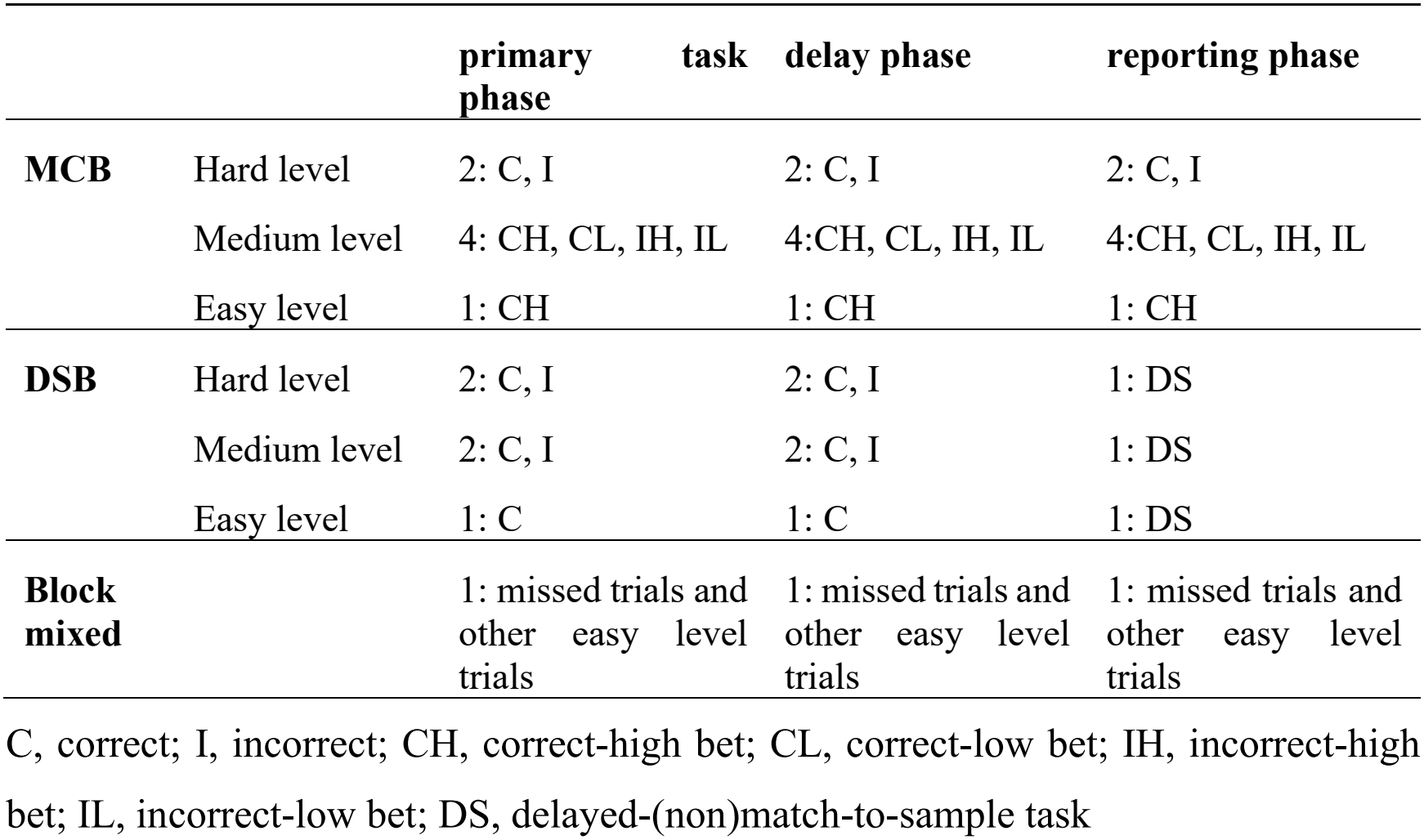
event types in the GLM1.

|  |  | **primary task phase** | **delay phase** | **reporting phase** |
|---|---|---|---|---|
| **MCB** | Hard level | 2: C, I | 2: C, I | 2: C, I |
|  | Medium level | 4: CH, CL, IH, IL | 4:CH, CL, IH, IL | 4:CH, CL, IH, IL |
|  | Easy level | 1: CH | 1: CH | 1: CH |
| **DSB** | Hard level | 2: C, I | 2: C, I | 1: DS |
|  | Medium level | 2: C, I | 2: C, I | 1: DS |
|  | Easy level | 1: C | 1: C | 1: DS |
| **Block mixed** |  | 1: missed trials and other easy level trials | 1: missed trials and other easy level trials | 1: missed trials and other easy level trials |

C, correct; I, incorrect; CH, correct-high bet; CL, correct-low bet; IH, incorrect-high bet; IL, incorrect-low bet; DS, delayed-(non)match-to-sample task

Given that the primary task phase (confidence estimation phase) and the reporting phase in the MCB involved additional confidence-related processes compared to the DSB, we hypothesized that these phases would exhibit additional brain activity associated with confidence estimation and reporting. Accordingly, regions showing increased activation during the primary task phase and reporting phases in the MCB compared to the DSB were identified as components of the networks underlying confidence estimation and confidence reporting, respectively. For confidence maintenance, regions showing increased delay-period activity relative to baseline in MCB were interpreted as being engaged during the maintenance of confidence. Three contrast maps were generated for each difficulty level: corresponding to the brain networks underlying confidence estimation, reporting, and maintenance, and at each difficulty level: MCB versus DSB in the primary task phase, MCB versus DSB in the reporting phase, and the delay phase versus baseline in the MCB at each difficulty level. In all contrast, event types within the same block were weighted equally. For example, to calculate the contrast between MCB and DSB during the primary task phase at the medium difficulty level, we assigned a weight of 0.25 to each of the four event types in the MCB condition (CH, CL, IH and IL). Conversely, a weight of -0.5 was assigned to each of the two event types in the DSB condition (Correct (C) and Incorrect (I)). This approach ensured that the sum of weights for each condition remained balanced at 1 and -1, respectively. Then, the group-level analysis for each contrast was performed by a mixed-effect analysis. For surface analysis, statistical significance was defined as the vertex-level threshold of p < 0.05, and cluster-level corrected p < 0.05, with a cluster size greater than 30 mm^2^. For subcortical regions (MNI305 space within FreeSurfer), significance was determined using GRF correction, with voxel-level threshold of *p* < 0.05, cluster-level threshold of *p* < 0.05. Only positive beta contrasts were considered.

### Network similarity

We quantified network similarity (**Supplementary Fig. 4**) by calculating spatial Pearson’s correlation between pairs of contrast maps. This analysis was conducted on group-level contrast maps, using whole maps as well as thresholded maps. Analyses were conducted separately for the left hemisphere, right hemisphere, and subcortical regions. For whole-map analyses, all vertices or voxels were included. For thresholded maps, we restricted the analysis to vertices or voxels within a union mask comprising regions that showed significant effects in the group-level contrast map of each difficulty level (*p* < 0.05).

GLM2 included 21 event types (**Table 2**): 3 phases × 2 performance types (correct/incorrect) in the RDM task × 2 bet types (high/low) in MCB; correct or incorrect RDM trials in DSB; delay and reporting phases in DSB; and the three phases of missed trials. Trials were collapsed across difficulty levels, except for the reporting phase, where hard and medium levels were collapsed separately from easy trials. The reporting phase at the easy level in each block was treated as a separate event type. The event onsets and durations mirrored those in GLM1. Regressors were modeled separately for each run. GLM2 generated four main contrast maps: (1) MCB versus DSB in the primary task phase, reflecting the brain network underlying confidence estimation (**Fig. 2A**); (2) MCB versus DSB in reporting phase, reflecting brain network underlying confidence reporting (**Fig. 4A**), (3) delay phase versus baseline in the MCB, reflecting the network underlying confidence maintenance (**Fig. 3A**) and (4) delay phase versus baseline in the DSB, reflecting the networks maintaining a visual item (**Fig. 3B**). To compare confidence maintenance with visual-item maintenance, we generated an additional contrast map comparing MCB versus DSB during the delay phase, masked by the combined map of confidence maintenance and the visual item maintenance networks (**Fig. 3C**). For surface analyses, significance was controlled at voxel-level q < 0.05 (FDR-corrected) with cluster size > 30 mm². For subcortical regions, significance was determined using GRF correction (voxel-level *p* < 0.05, cluster-level *p* < 0.05).

**Table 2.** event types in the GLM2.

|  | **primary task phase** | **delay phase** | **reporting phase** |
|---|---|---|---|
| **MCB** | 4: CH, CL, IH, IL<br>(collapsed all difficulty levels) | 4:CH, CL, IH, IL<br>(collapsed all difficulty levels) | 4:CH, CL, IH, IL<br>(collapsed hard and medium levels)<br>1: CH in the easy level |
| **DSB** | 2: C, I<br>(collapsed all difficulty levels) | 1<br>(collapsed all difficulty levels) | 1<br>(collapsed hard and medium levels)<br>1:DS in the easy level |
| **Missed trials** | 1 | 1 | 1 |

C, correct; I, incorrect; CH, correct-high bet; CL, correct-low bet; IH, incorrect-high bet; IL, incorrect-low bet; DS, delayed-(non)match-to-sample task

Four contrast maps contained large clusters spanning multiple anatomical regions (**Fig 2A**, **3A**, **B**, and **4A**). To provide a more detailed anatomical description, these clusters were subdivided using a surface-based watershed procedure (Rettmann et al., 2002). Within each parent cluster, the statistical threshold (T) was progressively increased according to T=S_min_+*r*\*(S_max_-S_min_), where S_min_ and S_max_ were the minimum and maximum statistical values within the cluster and the relative threshold (*r*) *r*anged from 0.05 to 0.95 in steps of 0.01. At each threshold, suprathreshold vertices were grouped into connected surface components. A component was retained as a seed if it exceeded 65 mm^2^ and remained stable without splitting across a relative-threshold interval of at least 0.03. The threshold yielding the largest number of qualifying seeds was selected; when multiple thresholds yielded the same maximum number, the configuration that remained stable over the widest threshold interval was preferred. If a tie remained, the lower threshold was chosen. The selected seeds were then expanded across the original parent cluster using a descending watershed procedure on the cortical surface. The parent cluster was thereby partitioned into connected, nonoverlapping subclusters. Adjacent subclusters were subsequently merged when their peak vertices were within 10 mm along the cortical surface and the relative depth of the separating valley was <0.1. Final subcluster boundaries were recalculated after merging. Note that this subdivision was used solely to refine the anatomical description of already significant parent clusters and was not treated as an additional inferential analysis. These subclusters are outlined by black contours in **Supplementary Fig. 5**.

Anatomical information for each cluster and subcluster, including the MNI coordinates of the cluster centroid and the cluster area on the cortical surface or cluster volume in subcortical regions, is reported in **supplementary tables 1–8**. The anatomical label of each cluster centroid is assigned according to the Desikan-Killiany atlas (Desikan et al., 2006), AAL atlas (Tzourio-Mazoyer et al., 2002) and Brodmann parcellation.

For GLM3, preprocessed cortical images generated in FreeSurfer (in surface format) were converted to 3D volume format, and the model was estimated using SPM12 (https://www.fil.ion.ucl.ac.uk/spm/software/spm12/). In the model, each phase of each trial was modeled as an event convolved with the SPM hemodynamic response function. Regressor onsets and durations were defined the same as in GLM1, and six head motion parameters were included as regressors. Data points with excessive head motion were modeled as a separate regressor.

### Comparing metacognitive brain networks across the three phases

In order to quantify differences between networks, we computed a Dice dissimilarity score defined as:

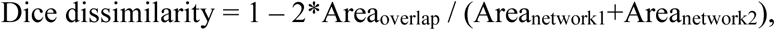

where Area_overlap_ denotes the area of overlapped regions of the two brain networks, while Area_network1_ and Area_network2_ denote the area of regions in each brain network respectively. The Dice dissimilarity was computed separately for each hemisphere or the subcortical regions (MNI305 mask), and was then averaged.

### Confidence-level and metacognitive-performance related regions

We identified brain regions of which activity was associated with confidence level or metacognitive performance during each phase. This was achieved by generating two contrast maps in each phase using GLM1: (1) high-bet versus low-bet trials, and (2) good (CH and IL) versus poor (CL and IH) metacognitive trials. These contrasts were restricted to medium-difficulty trials, rather than hard- or easy-difficulty trials, for two main reasons. First, as noted in our behavioral results, metacognitive sensitivity (meta-*d*’) reached extreme values at hard and easy difficulty levels, suggesting that neural activity in these trials might not provide reliable resolution. Second, trial types were unbalanced at the hard and easy levels: hard level was dominated by CL and IL trials, while easy level was dominated by CH trials (**Supplementary Fig. 1D**). For each phase, the two contrast maps were tested within the corresponding phase-specific network mask identified by GLM2. In surface analyses, statistical significance was set at vertex-level p < 0.01, cluster-level corrected p < 0.05, with cluster size > 30 mm². For subcortical analyses, GRF correction was applied with a voxel-level threshold of p < 0.01 and cluster-level corrected p < 0.05.

In the paradigm, payoff feedback was presented 0.3 s after the second response (**Fig. 1A**). Because the feedback occurred in close temporal proximity to the reporting phase, the BOLD signal following the report could be influenced by the payoff outcome. This is a potential confound because the contrasts used to identify confidence-level- and metacognitive-performance-related activity were partially associated with different payoff values. Specifically, the high-bet versus low-bet contrast also differed in payoff value (high versus low bet: +3 versus +4), and the good versus poor metacognitive-performance contrast was associated with higher versus lower payoff values (+5 versus +2). Therefore, a region encoding payoff value could appear in these contrast maps even if it was not specifically related to confidence level or metacognitive performance. To separate confidence-level and metacognitive-performance effects from payoff-related activity, we applied a linear mixed-effects model to each cluster identified in the two contrast maps during the reporting phase. The model tested whether neural activity differed between behavioral conditions after controlling for payoff values and inter-subject variability. The model was defined as:

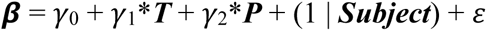

where: *β* represents the beta weights of reporting phase for medium-level trials, extracted from the beta estimates in GLM3; ***T*** is a categorical predictor coding the behavioral condition: high-bet versus low-bet trials for the confidence-level contrast, or good versus poor metacognitive trials for the metacognitive-performance contrast; ***P*** denotes the continuous predictor representing the fixed effect of the payoff value; ***(1 | Subject)*** is the random intercept accounting for individual variability; ε is the residual error term. γ_0_, γ_1_ and γ_2_ represents the intercept and weights of the two predictors, respectively. The model was implemented using MATLAB’s *fitlme* function. We specifically focused on the significance of γ_1_ which tests whether activity in a given cluster distinguished the behavioral categories after accounting for payoff. Only clusters where γ_1_ reached statistical significance (*p*<0.05) were retained in the two contrast maps (**Fig. 4B** and **C**).

### Cross-subject correlation between regional activity and behavioral measures

To examine whether regional activity was associated with behavioral performance during the confidence estimation and reporting phases, we computed cross-subject Pearson’s or Spearman’s correlation coefficients between regional activity in the corresponding phase and behavioral measures (*d*’, meta-*d*’, and meta-*d*’/*d*’). Regional activity was quantified using beta estimates extracted from several contrasts in GLM1 at the medium difficulty level. For the confidence-level-related regions, the tested contrasts included phase activity versus baseline in MCB, MCB versus DSB, and high-bet versus low-bet trials. For metacognitive-performance-related regions, the examined contrasts included good versus poor metacognitive trials, as well as good and poor metacognitive trials separately versus baseline. The same contrast structure was applied to both the confidence-estimation and confidence-reporting phases. For each correlation between activity of a contrast and a behavioral measure, p values were Bonferroni corrected for the number of tested regions. For the confidence-level-related regions during the confidence estimation (**Fig. 2B**), three regions were tested (anatomically adjacent clusters were pooled into a single region within each hemisphere, **Supplementary Table 2**). For the confidence-level-related regions during the confidence reporting (**Fig. 4B**), eight regions were tested (the two left dACC clusters and the two right IFG clusters were each pooled into one region, respectively, **Supplementary Table 7**).

### ROI time course analysis

To characterize the temporal profiles of blood-oxygen-level-dependent (BOLD) responses in the regions of interest (ROIs; **Fig. 5B, D**), ROI time courses were extracted from the preprocessed fMRI data after linearly regressing out head-motion parameters. The time courses were temporally upsampled from the original TR of 1.5 s to a resolution of 0.5 s using linear interpolation. For each trial, an 18-s time window was extracted and aligned to the 0.5-s bin corresponding to either the primary or the second response. For analyses aligned to the second response, only medium- and hard-difficulty trials were included because these difficulty levels showed similar overall activation patterns during confidence reporting and were used to generate the contrast map shown in **Fig. 4A**. To reduce variability in BOLD dynamics caused by the difference of reaction time (RT), trials were restricted to those with RTs falling within the mean ± SD of the pooled RT distribution across all subjects. For time courses aligned to the primary response, this criterion was applied to primary-task RTs, yielding an RT range of 0.69–1.31 s and retaining 208.11 ± 44.57 (mean ± SD) trials per subject. For time courses aligned to the second response, RTs for the second response were pooled across the two blocks to define a common RT range, yielding a range of 0.59–1.20 s and retaining 141.26 ± 55.29 trials per subject (MCB: 50.11 ± 25.83; DSB: 91.15 ± 31.78). To account for the delayed onset of the BOLD response (approximately 2– 3s; (Boynton et al., 1996; Huettel & McCarthy, 2000; Logothetis et al., 2001)), time courses were shifted by 3 s relative to the corresponding behavioral event. Percentage signal changes were then calculated relative to the signal at 3s after the behavioral event. Differences in BOLD signal between the MCB and DSB conditions were assessed at each time point using paired, right-tailed Student’s t-tests.

### Functional connectivity maps of dACC subdivisions

To examine whole-brain functional connectivity patterns of the dACC-d and dACC-v (**Supplementary Fig. 7**), we used the beta-series method (Rissman et al., 2004). Specifically, we first defined ROIs for each dACC subdivision. To ensure spatial separation and avoid overlap between the ROIs, we applied a stringent threshold (p < 0.0002) to the contrast maps representing the confidence-formation and confidence-reporting networks. The resulting surface-based ROIs were then converted into 3D volume format. For each participant, we extracted mean beta value across voxels within each ROI for each trial and phase. These trial-wise beta values were concatenated to construct ROI- and phase-specific beta series. Voxel-wise beta series were constructed in the same manner for each voxel in the brain. Outliers, defined as values exceeding ±3 standard deviations from the mean (calculated independently for each ROI/voxel, phase, and subject), were excluded. For each ROI, Pearson’s correlation coefficients were computed between its beta series and the beta series of every voxel in the brain. Connectivity maps from homologous ROIs in the left and right hemispheres were then averaged to generate the final whole-brain connectivity maps for each dACC subdivision. For analyses of whole-brain functional connectivity during the reporting phase, we used medium and hard-difficulty trials.

## Acknowledgements and funding sources

This research was supported by the Shanghai Municipal Science and Technology Major Project (Grant No. 2019SHZDZX02). We acknowledge the help from the functional brain imaging platform, the platform for psychophysical experiments at Center for Excellence in Brain Science and Intelligence Technology. We thank Wenjing Cao for help with performing psychophysical experiments and organizing the fMRI experiments, and to Rory Bufacchi for help with data analysis.

## Author contributions

Zhiwei Wang and Vishal Kapoor designed the experiments; Zhiwei Wang conducted experiments, collected and analyzed the data. Zhiwei Wang, Vishal Kapoor and Yusuke Murayama interpreted the results; Zhiwei Wang and Vishal Kapoor wrote the manuscript with help from Yusuke Murayama; Vishal Kapoor supervised the study; Nikos K. Logothetis provided resources, infrastructure and supported the research.

## Code sharing plans

The analysis code supporting the findings of this study will be made available upon acceptance for publication in a peer-reviewed journal.

## Data sharing plans

The data that support the findings of this study are available from the corresponding author upon reasonable request.

## Supplementary material

## Supplementary Methods

### Experimental paradigm (Psychophysical experiment)

The paradigm consisted of two block types: metacognition block and delayed-(non)match-to-sample block, abbreviated as MCB and DSB, respectively. In each session, two blocks of each type were presented arranged as a fixed sequence: DSB-MCB-DSB-MCB. Each trial in the blocks consisted of two sequential tasks. The first task was a random-dot-motion (RDM) direction discrimination task which is common to both blocks, while the second task was a wagering task in MCB and a delayed-(non)match-to-sample task in DSB.

### Random-Dot-Motion (RDM) direction discrimination task

Each RDM trial began with three dots: a yellow fixation dot (0.3 degrees of visual angle ( ° )) at the center and two red dots (0.2°) presented at an eccentricity of 8° to the left and right of center. Participants were instructed to fixate on the yellow dot for 0.2–1s (mean 0.5 seconds, each value borrowed from a truncated exponential distribution). Following fixation, a random dot pattern (100 white dots, 0.15° diameter per dot) was displayed at the center within a 5° circular aperture. A subset of dots moved coherently in either the left or right direction (speed = 6 °/s). This coherent motion was implemented using three interleaved sets of dots; each set was updated every three frames. The position of the remaining dots was randomly updated each frame. Participants were instructed to indicate the perceived direction of motion by saccading to the corresponding red dots within 3 seconds and maintaining fixation within a 3° window for 0.5 seconds. During this maintenance period, only the chosen dot was kept on the screen. The random dot pattern and the unchosen target were removed. This is referred to as the primary response. In MCB, but not in DSB, participants were additionally instructed to generate a confidence judgment about the correctness of their primary response.

### Wagering task

In MCB, the RDM task was followed by a wagering task, wherein the participants indicated their confidence estimate by betting. After the primary response, a central red square (0.6°) was presented for a variable delay of 1.5–2.5 s. Subsequently, two betting symbols (a magenta triangle and a yellow cross, 2°) were randomly displayed at an eccentricity of 8° to the left and right of the central square. At the same time, the central square changed color to either magenta or yellow. The symbol whose color matched the central square served as the high-bet option; the other symbol was the low-bet option. The spatial positions (left/right) of the high- and low-bet options were randomized across trials. Participants indicated their bet by saccading to one of the symbols within 3 seconds and holding the fixation within a 3° window for 0.5 seconds. The chosen symbol kept on the screen for 0.5 seconds as the feedback of participants’ response. Then a score subtending 2.5° of font size in height was presented at the center of the screen for 1 second. High-bet responses were awarded ‘+4’ points for correct and ‘-1’ point for incorrect RDM responses; low-bet responses awarded ‘+3’ points for correct and ‘+1’ point for incorrect responses.

### Delayed-(non)match-to-sample task

In DSB, participants were not instructed to perform confidence judgement. After the RDM task, one of the betting symbols in the wagering task was briefly presented as a sample stimulus for 0.4s. This was followed by a delay period (1.5–2.5 seconds) during which a red square (0.6 °) on the center of the screen. Participants were instructed to remember the sample during the delay. At the end of this delay, the two symbols reappeared in the same configuration as in the wagering task, and the central square turned into either a filled or an open green square. Participants reported their memory of the sample by saccading to one of the symbols within 3 seconds and holding the fixation within a 3° window for 0.5 seconds. The subjects were instructed to choose the symbol matching the sample when the square was filled, and to choose the non-matched one instead when the square was open. The chosen option kept on the screen for 0.5 seconds as the feedback of participants’ response. A score was then presented for 1 second. In this block, RDM and the delayed sample tasks were independent. Correct responses awarded 2 points per task, while incorrect responses yielded 0 points.

We instructed the participants to respond as quickly as possible. If no response was made in either task, a message (“Phase 1 No response” or “Phase 2 No response”) appeared at the end of the trial, and the trial was repeated at the end of the block. Similarly, trials with blinks or fixation breaks were aborted and rescheduled at the end of the block in order to guarantee that each participant completed the same number of trials.

### Comparison of reaction times of the second response between two blocks

RT_cr_ were significantly shorter than the RT required to report visual content from working memory at all difficulty levels (hard level: t(26)=-4.97, *p* = 5.46×10^-5^; medium level: t(25) = -5.83, *p* = 1.34×10^-5^; and easy level: t(25) = -2.57, *p* = 0.017; two-tail paired t-test, FDR corrected, **Supplementary Fig. 2B**). This finding suggests that reporting internally generated information—namely a self-generated confidence estimate—may be faster than reporting externally presented visual information retrieved from working memory. Alternatively, the difference could reflect variations in task demands or response rules between the wagering task and the delayed-(non)match-to-sample task, an issue that future work should address.

## Supplementary Figures

**Supplementary Fig. 1.**
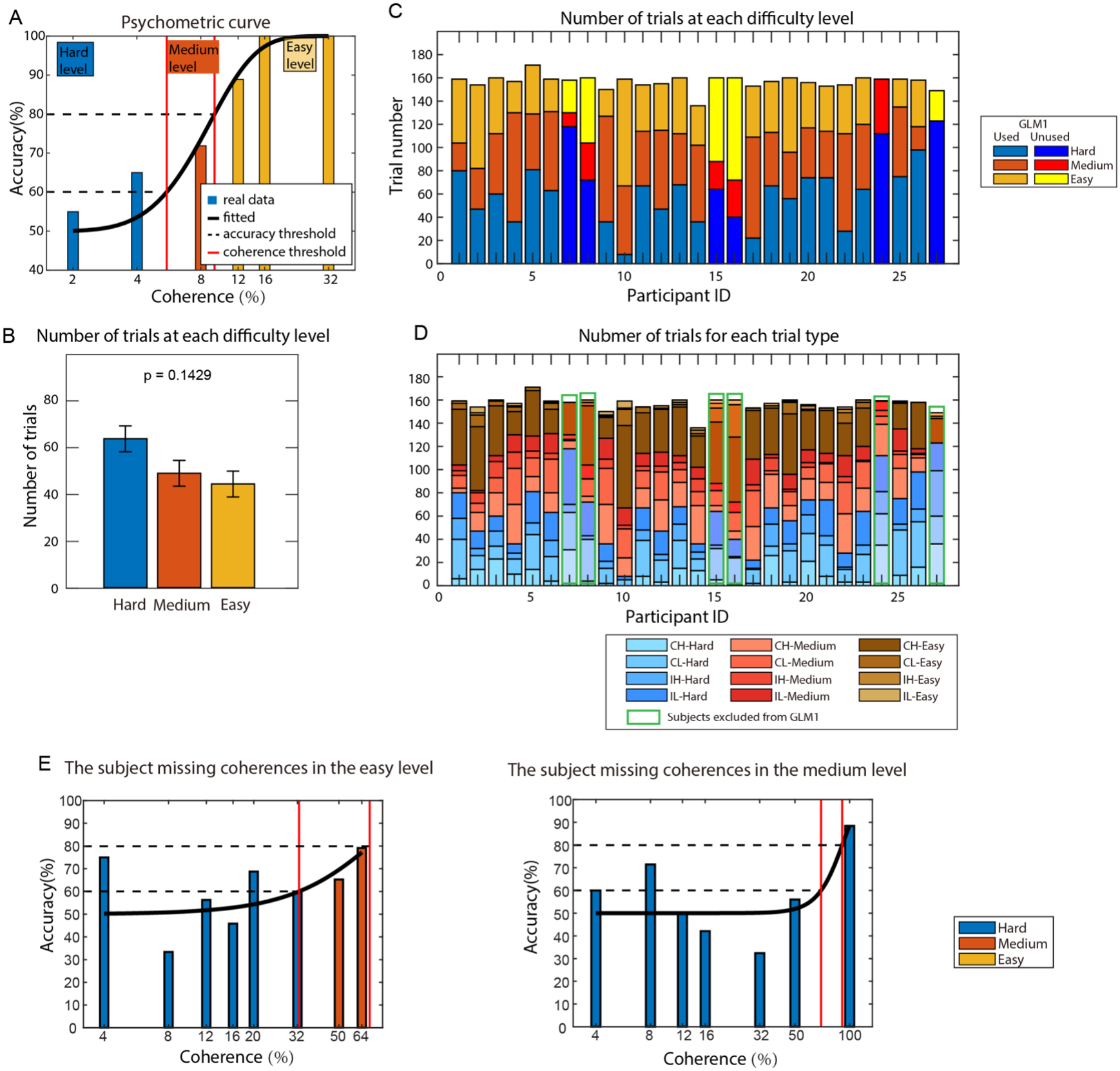
Classification of difficulty levels and distribution of trials across difficulty levels. (**A**) Illustration of the procedure used to classify motion coherences into hard, medium, and easy difficulty levels. Colored bars represent observed accuracy at each tested motion coherence for a representative participant. The black curve shows the psychometric curve fitted to accuracy as a function of motion coherence. Dashed horizontal lines indicate the selected accuracy thresholds (60% and 80%), and vertical red lines indicate the corresponding coherence values on the psychometric curve (i.e., coherence thresholds). Coherences between the two thresholds were classified as medium difficulty, whereas coherences below and above the thresholds were classified as hard and easy difficulty, respectively. (**B**) Group-averaged numbers of trials for each difficulty level. Error bars denote the standard error of the mean (SEM). The p-value was obtained from a chi-square test evaluating whether the distribution of trials across the three difficulty levels differed from a uniform distribution. (**C**) Number of trials at each difficulty level for individual participants. (**D**) Number of trials for each trial type (e.g., CH-Hard, CH-Medium, etc.) for individual participants. In (C) and (D), the subjects are sorted by ascending meta-*d*’ as in Fig. 1E. (**E**) Examples of the two participants who lacked trials at a difficulty level following performance-based classification: one participant had no easy-difficulty trials (left), and the other had no medium-difficulty trials (right).

**Supplementary Fig. 2.**
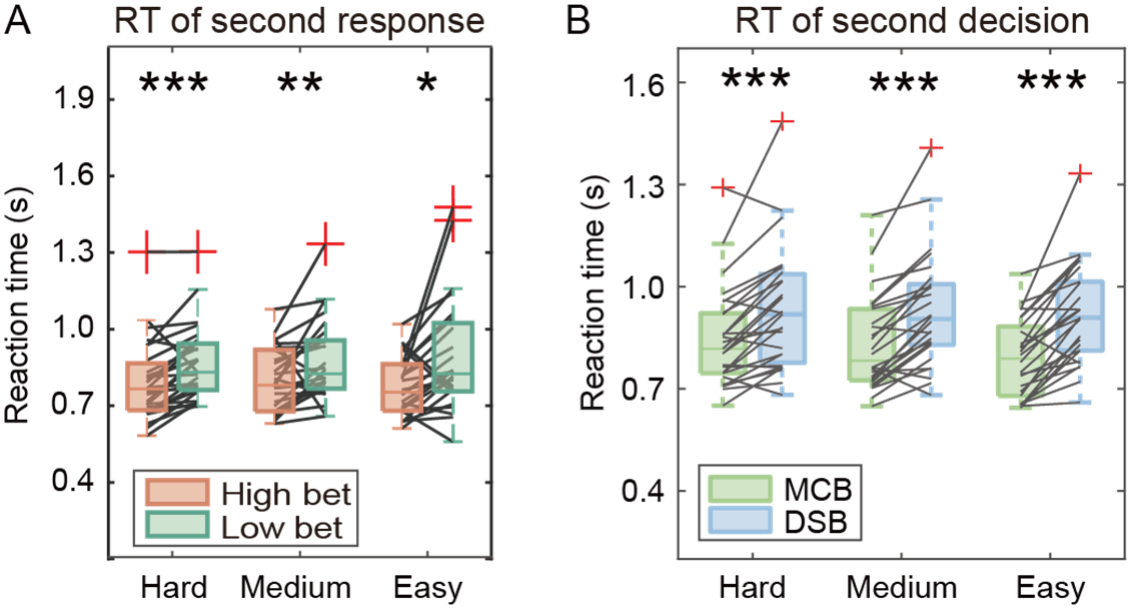
Reaction times (RTs) of the second response across difficulty levels. (**A**) Comparison of the second-response RTs between high-bet and low-bet trials at each difficulty level. (**B**) Comparison of second-response RTs between the MetaCognition Block (MCB) and the Delayed-(non)match-to-Sample Block (DSB) across the three difficulty levels. *** p < 0.001; ** p < 0.01; * p < 0.05.

**Supplementary Fig. 3.**
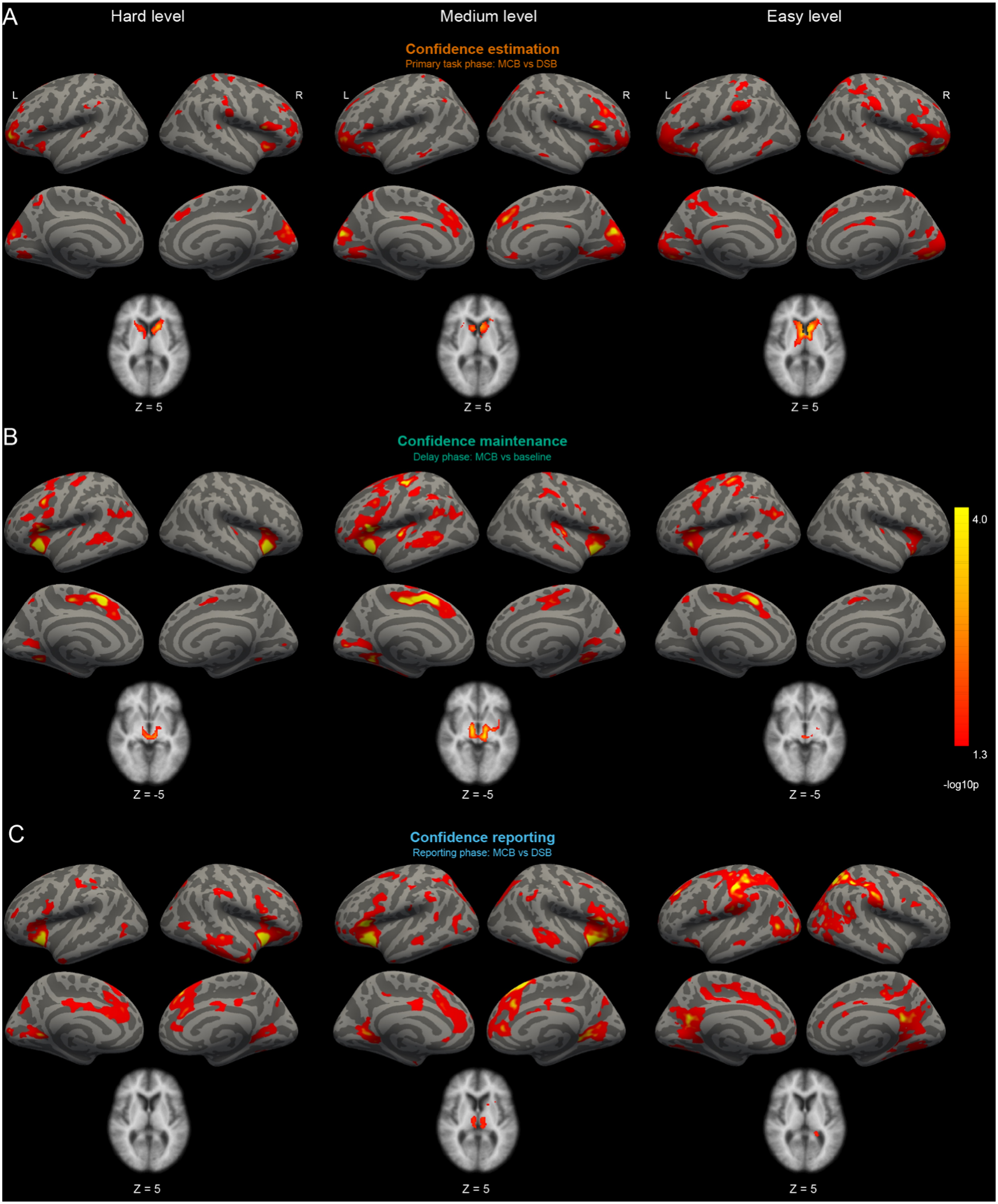
Brain networks associated with (A) confidence estimation, (B) confidence maintenance, and (C) confidence reporting at each difficulty level. Cortex: vertex-wise p< 0.05, cluster-level corrected p< 0.05, cluster area >30mm^2^. Subcortical regions, voxel-wise p<0.05, cluster-level GRF-corrected p<0.05. Only positive activation maps are shown. L, left hemisphere; R, right hemisphere.

**Supplementary Fig. 4.**
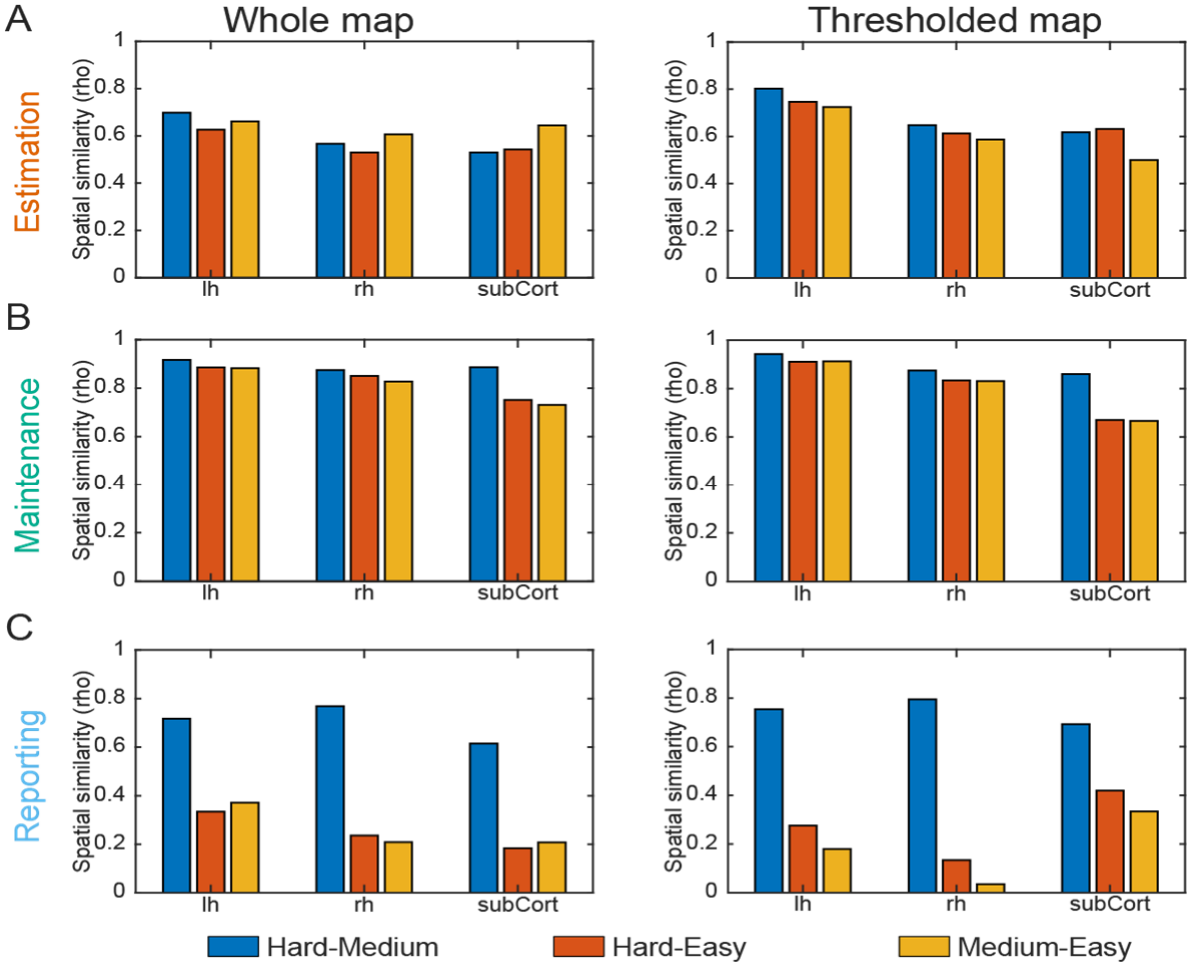
Spatial similarity of brain networks across difficulty levels for (**A**) confidence estimation, (**B**) confidence maintenance, and (**C**) confidence reporting. Spatial similarity, measured by spatial correlation, was computed using the group-level whole-brain (unthresholded) map (left panels) and the group-level thresholded map (right panels). Thresholded maps include only vertices/voxels within a union mask comprising regions that showed significant effects in the group-level contrast map of each difficulty level (p < 0.05). lh, left hemisphere; rh, right hemisphere; subCort, subcortical regions including cerebellum.

**Supplementary Fig. 5.**
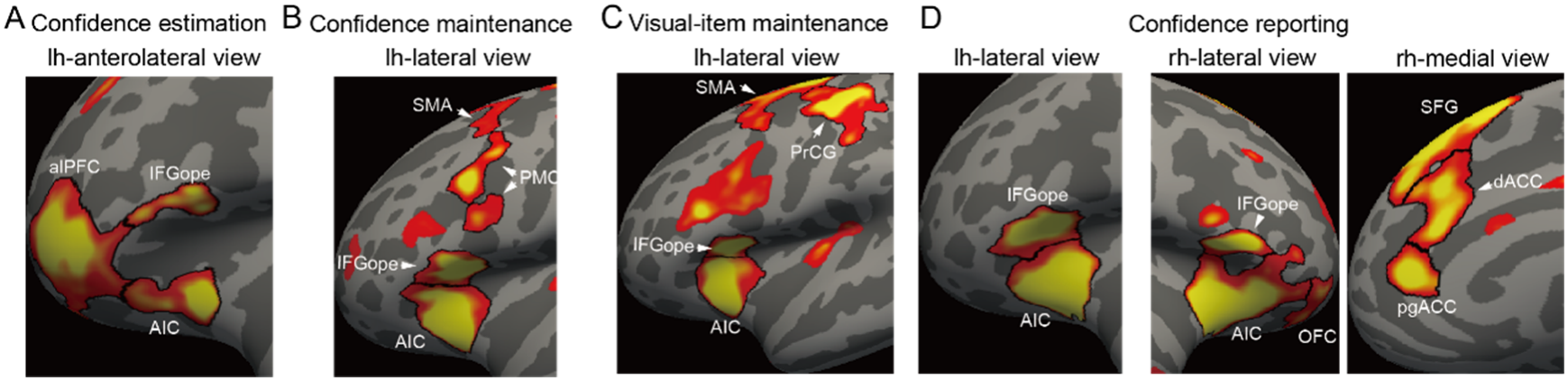
Subdivision of large clusters in the brain maps associated with (A) confidence estimation, (B) confidence maintenance, (C) visual-item maintenance, and (D) confidence reporting. Black contours delineate subclusters (see **Methods**). The anatomical information of each cluster is reported in **Supplementary Tables 1, 3, 4** and **5**.

**Supplementary Fig. 6.**
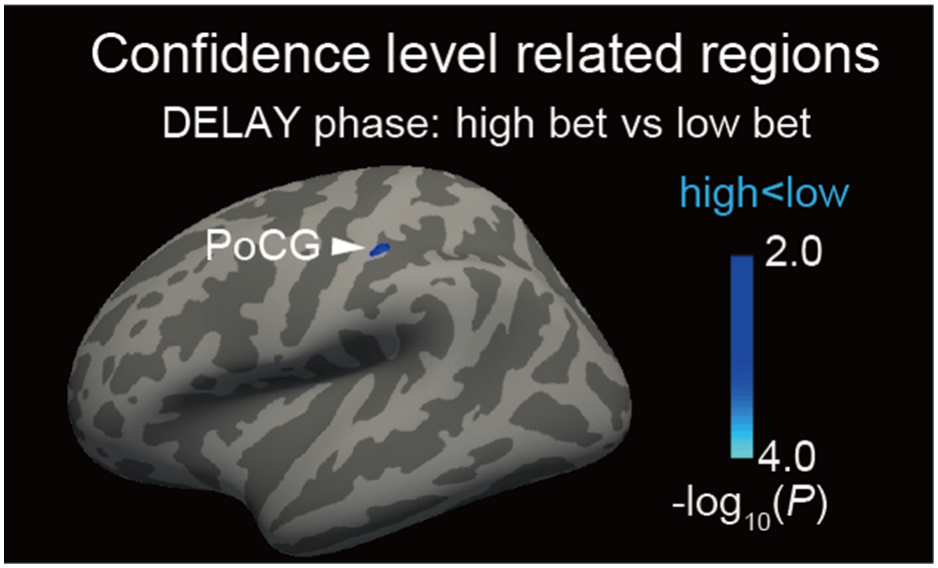
Brain activity covaried with confidence levels during confidence maintenance. Postcentral gyrus (PoCG) within the network of confidence maintenance showed significantly lower activity for the high-bet than the low-bet trials (vertex-wise threshold, p < 0.01, cluster-level corrected p<0.05).

**Supplementary Fig. 7.**
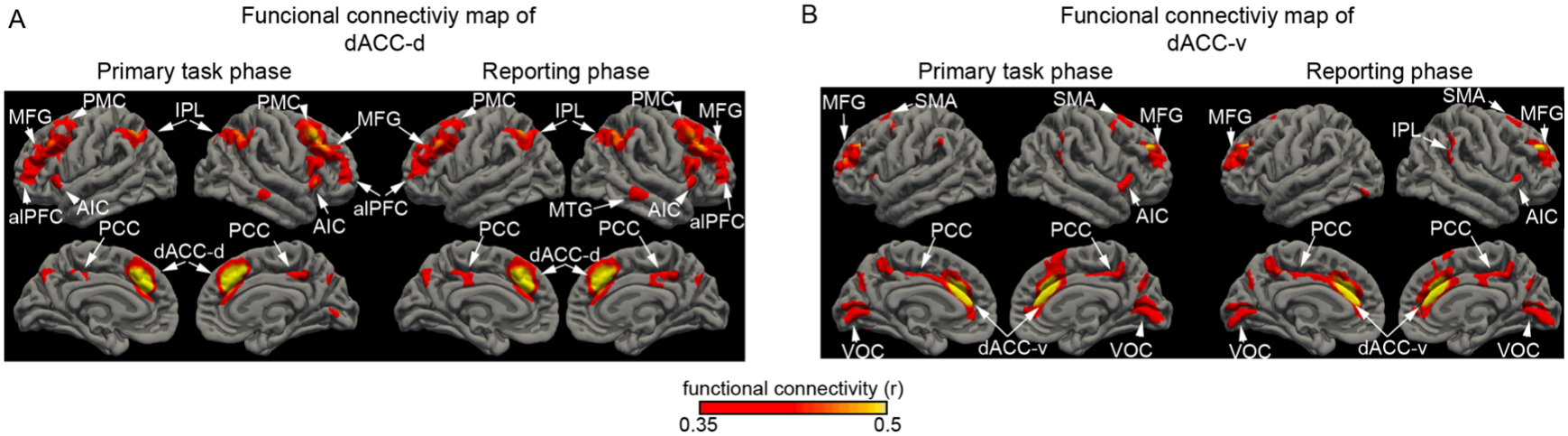
Whole-brain functional connectivity patterns (*r* ≥0.35) of the dorsal (**A**) and ventral (**B**) subdivisions of the dorsal anterior cingulate cortex (dACC) during the confidence-estimation and confidence-reporting phases, respectively. The regions of interest (ROIs) for the dorsal (dACC-d) and ventral (dACC-v) subdivisions were defined from the confidence-estimation and confidence-reporting activation maps, respectively, using a threshold of *p* < 0.0002 (see **Fig. 5C**). dACC-d, dorsal subdivision of the dorsal anterior cingulate cortex; dACC-v, ventral subdivision of the dorsal anterior cingulate cortex; MFG, middle frontal gyrus; alPFC, anterior lateral PFC; AIC, anterior insular cortex; IPL, inferior parietal lobule; SMA, supplementary motor area; PMC, premotor cortex; PCC, posterior cingulate cortex; MTG, middle temporal gyrus; VOC, visual occipital cortex.

**Supplementary Fig. 8.**
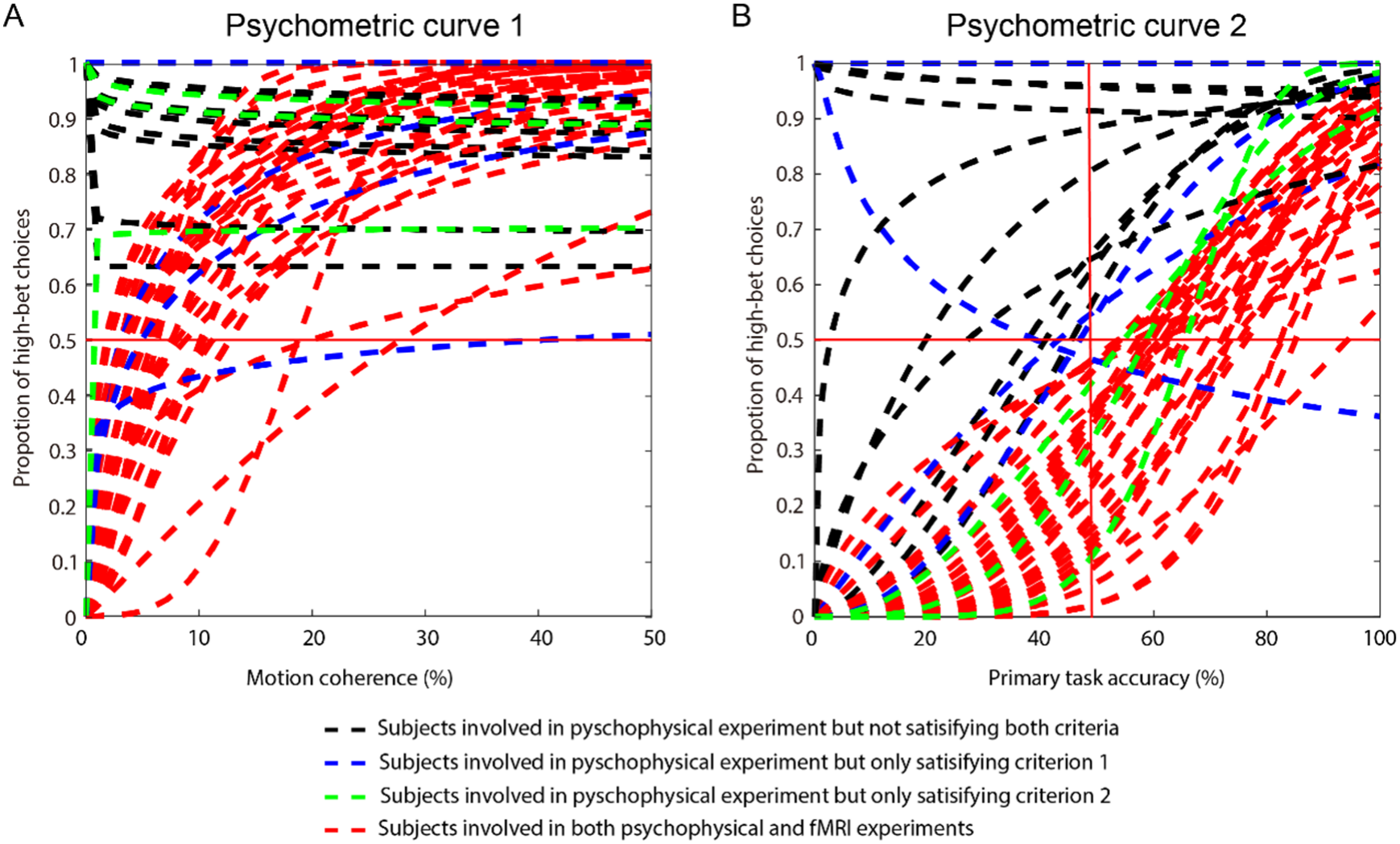
Psychometric functions relating the proportion of high-bet choices with (A) motion coherence and (B) primary-task accuracy at each motion coherence level in the psychophysical experiment. Criterion 1: there was a coherence level (between 1 and 100) on the psychometric function where the subject displayed equal probability of high or low bets (corresponding to 0.5 on y axis in (A)); criterion 2: when the primary-task accuracy was 50%, the proportion of high-bet choices should not be higher than 0.5.

## Supplementary tables

**Supplementary Table 1.** Anatomical information of clusters from the network underlying confidence estimation.

| **Cluster Number** | **MNI X** | **MNI Y** | **MNI Z** | **Area(mm2)** | **ROI Name** | **Abbreviation** | **Anatomical name from Desikan-Killiany atlas** | **Anatomical name from AAL atlas** | **Brodmann Area** |
|---|---|---|---|---|---|---|---|---|---|
| **Left** |  |  |  |  |  |  |  |  |  |
| 1 | -37.5 | 35.1 | -2.4 | 2843.56 | pars triangularis of inferior frontal gyrus | IFGtri | parstriangularis | Frontal_Inf_Orb_L | BA47 |
|  | -36.9 | 44.2 | -2.8 | 1867.29 | anterior lateral PFC | alPFC | rostralmiddlefrontal | Frontal_Mid_Orb_L | BA47 |
|  | -32.5 | 22.3 | -7.6 | 595.34 | anterior insular cortex | AIC | insula | Insula_L | BA47 |
|  | -50.3 | 19 | 10 | 380.92 | pars opercularis of inferior frontal gyrus | IFGope | parsopercularis | Frontal_Inf_Tri_L | BA48 |
| 2 | -7.9 | -82.8 | 19.3 | 1339.65 | visual occipital cortex | VOC | cuneus | Cuneus_L | BA18 |
| 3 | -10.1 | -79.7 | -6.0 | 831.95 | visual occipital cortex | VOC | lingual | Lingual_L | BA18 |
| 4 | -9.7 | 32.2 | 31.7 | 358.87 | dorsal anterior cingulate cortex | dACC | superiorfrontal | Frontal_Sup_Medial_L | BA32 |
| 5 | -12.3 | 17.9 | 58.3 | 271.6 | superior frontal gyrus | SFG | superiorfrontal | Frontal_Sup_L | BA8 |
| 6 | -23.1 | 35.4 | 32.2 | 141.51 | dorsolateral PFC | dlPFC | rostralmiddlefrontal | Frontal_Mid_L | BA9 |
| 7 | -49.2 | -58.9 | 37.4 | 80.78 | angular gyrus | AG | inferiorparietal | Angular_L | BA39 |
| 8 | -12.2 | -61.6 | 58.6 | 58.73 | superior parietal lobule | SPL | superiorparietal | Precuneus_L | BA7 |
| 9 | -57.4 | -37.8 | 37.4 | 47.59 | supramarginal gyrus | SMG | supramarginal | SupraMarginal_L | BA40 |
| **Right** |  |  |  |  |  |  |  |  |  |
| 1 | 9.8 | -79.6 | 9.3 | 3018.95 | visual occipital cortex | VOC | pericalcarine | Calcarine_R | BA17 |
| 2 | 35.5 | 46.7 | 0.8 | 1917.24 | anterior lateral PFC | alPFC | rostralmiddlefrontal | Frontal_Mid_R | BA47 |
| 3 | 51.9 | 18.2 | 13.0 | 511.38 | pars opercularis of inferior frontal gyrus | IFGope | parsopercularis | Frontal_Inf_Oper_R | BA48 |
| 4 | 8.8 | 32.3 | 38.1 | 482.15 | dorsal anterior cingulate cortex | dACC | superiorfrontal | Cingulum_Mid_R | BA32 |
| 5 | 34.2 | 23.0 | -6.3 | 447.43 | anterior insular cortex | AIC | lateralorbitofrontal | Insula_R | BA47 |
| 6 | 43.7 | 28.8 | 30.4 | 239.53 | pars triangularis of inferior frontal gyrus | IFGtri | rostralmiddlefrontal | Frontal_Inf_Tri_R | BA45 |
| 7 | 33.8 | -36.6 | 38.5 | 48.92 | supramarginal gyrus | SMG | supramarginal | SupraMarginal_R | BA40 |
| **subcortical region and cerebellum** |  |  |  | **Area(mm3)** |  |  |  |  |  |
| 1 | 7.9 | 11.4 | 13.3 | 43664.00 | striatum | Str | Striatum |  |  |
| 2 | 43.6 | -61.0 | -34.8 | 18184.00 | right cerebellum | R.Cereb | R.Cerebellum |  |  |

Rows with blank entries in the “Cluster Number” column correspond to subclusters of the numbered cluster immediately above.

**Supplementary Table 2.** Anatomical information of clusters from the contrast map of high bet versus low bet during confidence estimation.

| **Cluster Number** | **MNI X** | **MNI Y** | **MNI Z** | **Area(mm2)** | **Contrast** | **ROI Name** | **Abbreviation** | **Anatomical name from Desikan-Killiany atlas** | **Anatomical name from AAL atlas** | **Brodmann Area** |
|---|---|---|---|---|---|---|---|---|---|---|
| **Left** |  |  |  |  |  |  |  |  |  |  |
| 1 | -9.6 | -81.2 | -5.9 | 687.49 | H>L | visual occipital cortex | VOC | lingual | Lingual_L | BA18 |
| 2 | -5.7 | -83.1 | 18.5 | 323.49 | H>L | visual occipital cortex | VOC | cuneus | Cuneus_L | BA18 |
| 3 | -13.2 | -88.3 | 25.8 | 165.76 | H>L | visual occipital cortex | VOC | superiorparietal | Occipital_Sup_L | BA18 |
| **Right** |  |  |  |  |  |  |  |  |  |  |
| 1 | 11.2 | -79.9 | -2.1 | 1231.99 | H>L | visual occipital cortex | VOC | lingual | Lingual_R | BA18 |
| 2 | 9.9 | -73.4 | 21.5 | 165.49 | H>L | visual occipital cortex | VOC | cuneus | Calcarine_R | BA18 |
| 3 | 16.3 | -86.5 | 23.8 | 93.02 | H>L | visual occipital cortex | VOC | superiorparietal | Occipital_Sup_R | BA18 |
| **subcortical region and cerebellum** |  |  |  | **Area(mm3)** |  |  |  |  |  |  |
| 1 | 9.9 | 6.7 | -1.2 | 3144.00 | H>L | striatum | Str |  |  |  |
| 2 | -11.9 | 4.9 | 0.7 | 2064.00 | H>L | striatum | Str |  |  |  |
| 3 | 31.7 | -89.1 | -14.9 | 528.00 | H>L | right cerebellum | R.Cereb | R.Cerebellum |  |  |
| 4 | 47.5 | -70.9 | -39.4 | 72.00 | H>L | right cerebellum | R.Cereb | R.Cerebellum |  |  |

**Supplementary Table 3.** Anatomical information of clusters from the network underlying confidence maintenance.

| **Cluster Number** | **MNI X** | **MNI Y** | **MNI Z** | **Area(mm2)** | **ROI Name** | **Abbreviation** | **Anatomical name from Desikan-Killiany atlas** | **Anatomical name from AAL atlas** | **Brodmann Area** |
|---|---|---|---|---|---|---|---|---|---|
| **Left** |  |  |  |  |  |  |  |  |  |
| 1 | -36.7 | 19.9 | 2.3 | 1810.41 | anterior insular cortex | AIC | insula | Insula_L | BA48 |
|  | -32.3 | 20.9 | -1.2 | 1091.48 | anterior insular cortex | AIC | insula | Insula_L | BA47 |
|  | -45 | 17.9 | 8.9 | 718.93 | pars opercularis of inferior frontal gyrus | IFGope | parsopercularis | Frontal_Inf_Oper_L | BA48 |
| 2 | -9.3 | 3.7 | 48.3 | 1431.8 | supplementary motor area | SMA | superiorfrontal | Supp_Motor_Area_L | BA6 |
| 3 | -34.3 | 5.4 | 40.1 | 1352.74 | premotor cortex | PMC | caudalmiddlefrontal | Precentral_L | BA6 |
|  | -37.3 | 6.7 | 37.2 | 552.79 | premotor cortex | PMC | caudalmiddlefrontal | Precentral_L | BA6 |
|  | -23.8 | 5.2 | 54 | 522.76 | supplementary motor area | SMA | superiorfrontal | Frontal_Mid_L | BA8 |
|  | -45.1 | 3.8 | 23.7 | 277.18 | premotor cortex | PMC | precentral | Precentral_L | BA6 |
| 4 | -34.8 | -24.0 | 52.0 | 530.68 | central sulcus | CS | precentral | Postcentral_L | BA4 |
| 5 | -52.2 | -40.9 | -1.1 | 496.3 | superior temporal sulcus | STS | bankssts | Temporal_Mid_L | BA21 |
| 6 | -25.0 | -54.1 | -6.8 | 366.97 | visual occipital cortex | VOC | lingual | Lingual_L | BA19 |
| 7 | -23.1 | -65.6 | 3.3 | 296.31 | visual occipital cortex | VOC | lingual | Lingual_L | BA19 |
| 8 | -40.4 | 24.7 | 20.6 | 212.66 | pars opercularis of inferior frontal gyrus | IFGope | rostralmiddlefrontal | Frontal_Inf_Tri_L | BA48 |
| 9 | -50.1 | -43.3 | 43.5 | 199.45 | supramarginal gyrus | SMG | supramarginal | Parietal_Inf_L | BA40 |
| 10 | -33.2 | 48.2 | 12.2 | 187.24 | anterolateral PFC | alPFC | rostralmiddlefrontal | Frontal_Mid_L | BA10 |
| 11 | -5.9 | -85.4 | 22.4 | 167.53 | visual occipital cortex | VOC | cuneus | Cuneus_L | BA18 |
| 12 | -16.3 | -15.6 | 64.1 | 146.65 | supplementary motor area | SMA | precentral | Paracentral_Lobule_L | BA6 |
| 13 | -38.8 | -59.1 | 23.2 | 145.15 | angular gyrus | AG | inferiorparietal | Angular_L | BA39 |
| 14 | -37.0 | -65.6 | 43.4 | 140.1 | angular gyrus | AG | inferiorparietal | Angular_L | BA7 |
| 15 | -35.5 | -25.9 | 2.0 | 77.88 | posterior insular cortex | PIC | insula | Insula_L | BA48 |
| 16 | -9.5 | -61.5 | 48.5 | 71.87 | precuneus | preCUN | precuneus | Precuneus_L | BA7 |
| 17 | -49.3 | -25.2 | 43.5 | 71.07 | postcentral gyrus | PoCG | postcentral | Parietal_Inf_L | BA3 |
| 18 | -12.6 | -83.5 | 4.4 | 65.11 | visual occipital cortex | VOC | pericalcarine | Lingual_L | BA17 |
| **Right** |  |  |  |  |  |  |  |  |  |
| 1 | 34.9 | 21.6 | 1.2 | 921.62 | anterior insular cortex | AIC | insula | Insula_R | BA47 |
| 2 | 28.2 | -51.9 | -5.8 | 90.09 | visual occipital cortex | VOC | lingual | Fusiform_R | BA37 |
| **subcortical region and cerebellum** |  |  |  | **Area(mm3)** |  |  |  |  |  |
| 1 | -4.0 | -19.2 | -15.0 | 19232.00 | thalamus | Thal |  |  |  |

Rows with blank entries in the “Cluster Number” column correspond to subclusters of the numbered cluster immediately above.

**Supplementary Table 4.**
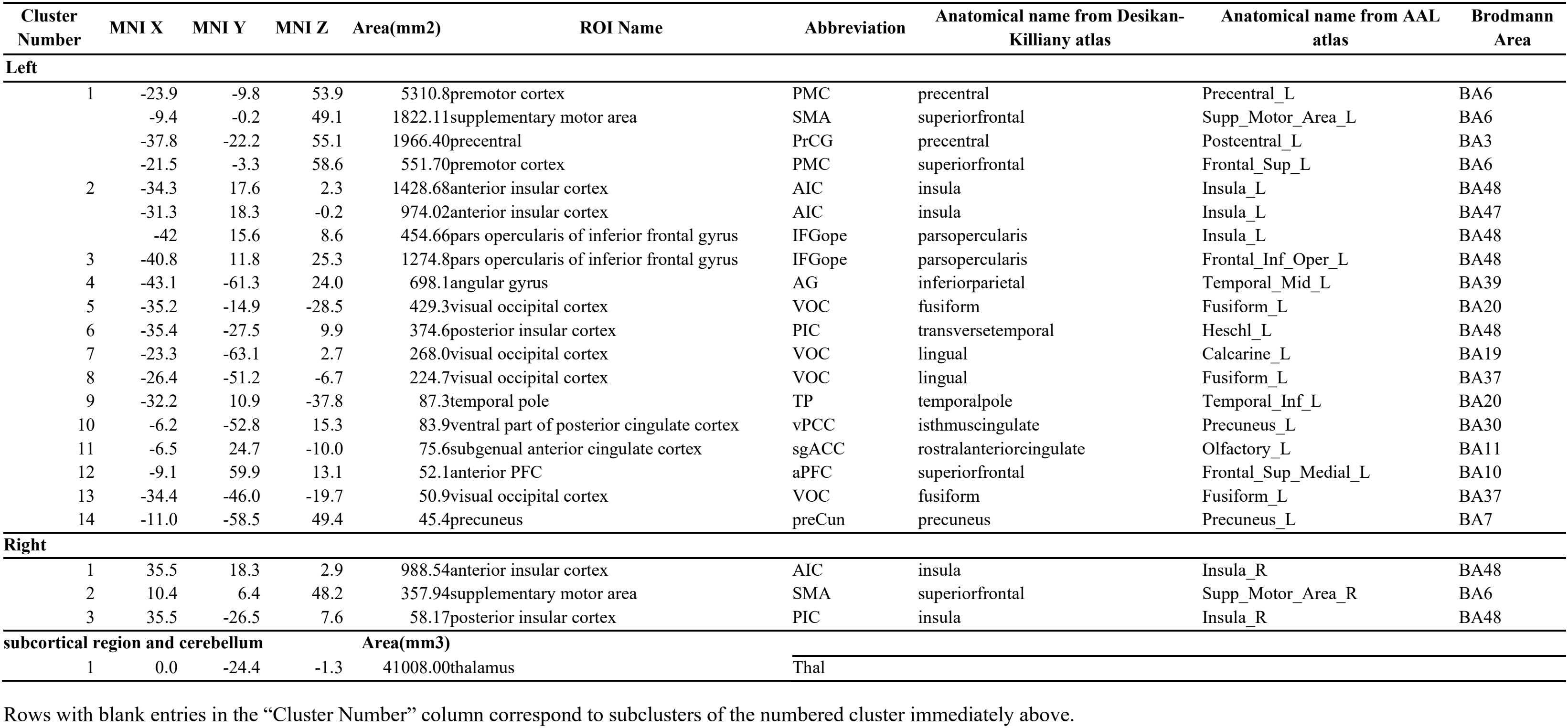
Anatomical information of clusters from the network underlying visual-item maintenance.

**Supplementary Table 5.** Anatomical information of clusters from the contrast map of confidence maintenance versus maintaining a visual item.

| **Cluster Number** | **MNI X** | **MNI Y** | **MNI Z** | **Contrast** | **Area(mm2)** | **ROI Name** | **Abbreviation** | **Anatomical name from Desikan-Killiany atlas** | **Anatomical name from AAL atlas** | **Brodmann Area** |
|---|---|---|---|---|---|---|---|---|---|---|
| **Left** |  |  |  |  |  |  |  |  |  |  |
| 1 | -5.9 | -85.4 | 22.4 | MCB>DSB | 167.53 | cuneus | CUN | cuneus | Cuneus_L | BA18 |
| 2 | -34.3 | 49.1 | 11.1 | MCB>DSB | 123.32 | anterior lateral PFC | alPFC | rostralmiddlefrontal | Frontal_Mid_L | BA10 |
| 3 | -45.6 | 29.0 | 1.6 | MCB>DSB | 116.88 | pars triangularis of inferior frontal gyrus | IFGtri | parstriangularis | Frontal_Inf_Tri_L | BA47 |
| 4 | -53.1 | 19.8 | 13.3 | MCB>DSB | 82.17 | pars opercularis of inferior frontal gyrus | IFGope | parsopercularis | Frontal_Inf_Tri_L | BA48 |
| 5 | -35.9 | 27.8 | -8.8 | MCB>DSB | 77.35 | lateral orbitofrontal cortex | lOFC | lateralorbitofrontal | Frontal_Inf_Orb_L | BA47 |
| 6 | -48.1 | -33.5 | -2.4 | MCB>DSB | 48.93 | superior temporal sulcus | STS | superiortemporal | Temporal_Mid_L | BA21 |
| 7 | -54.3 | -38.0 | 4.2 | MCB>DSB | 40.00 | superior temporal sulcus | STS | bankssts | Temporal_Mid_L | BA22 |
| 8 | -24.1 | -15.3 | 55.5 | MCB<DSB | 3409.68 | precentral gyrus | PrCG | precentral | Precentral_L | BA6 |
| 9 | -41.7 | -61.7 | 24.0 | MCB<DSB | 452.51 | inferior parietal lobule | IPL | inferiorparietal | Temporal_Mid_L | BA39 |
| 10 | -35.7 | -14.8 | -28.4 | MCB<DSB | 346.18 | fusiform gyrus | FG | fusiform | Fusiform_L | BA20 |
| 11 | -39.6 | 20.1 | 20.6 | MCB<DSB | 272.21 | pars opercularis of inferior frontal gyrus | IFGope | parsopercularis | Frontal_Inf_Tri_L | BA48 |
| 12 | -34.1 | -29.3 | 16.5 | MCB<DSB | 197.40 | posterior insular cortex | PIC | insula | Heschl_L | BA48 |
| 13 | -6.5 | 24.6 | -10.0 | MCB<DSB | 76.42 | subgenual anterior cingulate cortex | sgACC | rostralanteriorcingulate | Olfactory_L | BA11 |
| 14 | -9.1 | 59.9 | 13.1 | MCB<DSB | 52.10 | anterior PFC | aPFC | superiorfrontal | Frontal_Sup_Medial_L | BA10 |
| **Right** |  |  |  |  |  |  |  |  |  |  |
| 1 | 10.6 | 8.5 | 46.1 | MCB<DSB | 237.94 | supplementary motor area | SMA | superiorfrontal | Cingulum_Mid_R | BA32 |
| 2 | 38.1 | 12.7 | 10.4 | MCB<DSB | 132.80 | anterior insular cortex | AIC | parsopercularis | Insula_R | BA48 |
| **subcortical region and cerebellum** |  |  |  |  | **Area(mm3)** |  |  |  |  |  |
| 1 | -31.7 | -9.6 | -17.2 | MCB<DSB | 12136.00 | Left-Amygdala | L_Amyg | Left-Amygdala |  |  |
| 2 | -2.0 | 16.2 | -6.7 | MCB<DSB | 5176.00 | Right-Amygdala | R_Amyg | Right-Amygdala |  |  |

**Supplementary Table 6.** Anatomical information of clusters from the network underlying confidence reporting.

| **Cluster Number** | **MNI X** | **MNI Y** | **MNI Z** | **Area(mm2)** | **ROI Name** | **Abbreviation** | **Anatomical name from Desikan-Killiany atlas** | **Anatomical name from AAL atlas** | **Brodmann Area** |
|---|---|---|---|---|---|---|---|---|---|
| **Left** |  |  |  |  |  |  |  |  |  |
| 1 | -35.4 | 21.0 | -0.3 | 1800.78 | anterior insular cortex | AIC | insula | Insula_L | BA47 |
|  | -31.8 | 19.5 | -4.3 | 1070.35 | anterior insular cortex | AIC | insula | Insula_L | BA47 |
|  | -41.7 | 23.5 | 6.7 | 730.42 | pars opercularis of inferior frontal gyrus | IFGope | parsopercularis | Frontal_Inf_Tri_L | BA45 |
| 2 | -9.8 | 28.2 | 24.2 | 869.57 | dorsal anterior cingulate cortex | dACC | caudalanteriorcingulate | Cingulum_Ant_L | BA32 |
| 3 | -20.1 | -58.3 | 0.9 | 446.63 | lingual gyrus | LG | lingual | Lingual_L | BA19 |
| 4 | -10.4 | 22.4 | 55.9 | 360.00 | superior frontal gyrus | SFG | superiorfrontal | Frontal_Sup_L | BA8 |
| 5 | -4.5 | -4.5 | 32.0 | 115.52 | posterior cingulate cortex | PCC | posteriorcingulate | Cingulum_Mid_L | BA23 |
| 6 | -48.3 | -31.8 | -7.2 | 76.36 | superior temporal sulcus | STS | middletemporal | Temporal_Inf_L | BA21 |
| 7 | -44.9 | -61.2 | 2.2 | 41.51 | middle temporal area | MT | middletemporal | Temporal_Mid_L | BA37 |
| **Right** |  |  |  |  |  |  |  |  |  |
| 1 | 38.8 | 27.5 | -1.7 | 3104.77 | anterior insular cortex | AIC | insula | Insula_R | BA47 |
|  | 37.5 | 24.2 | -3 | 1104.59 | anterior insular cortex | AIC | lateralorbitofrontal | Insula_R | BA47 |
|  | 32.9 | 46.8 | -8.4 | 634.19 | orbitofrontal cortex | OFC | parsorbitalis | Frontal_Mid_Orb_R | BA47 |
|  | 50.2 | 19.3 | 10.6 | 578.87 | pars opercularis of inferior frontal gyrus | IFGope | parsopercularis | Frontal_Inf_Oper_R | BA48 |
| 2 | 10.2 | 30.5 | 37.9 | 2337.97 | dorsal anterior cingulate cortex | dACC | superiorfrontal | Cingulum_Mid_R | BA32 |
|  | 10.3 | 30.2 | 49.2 | 1378.35 | superior frontal gyrus | SFG | superiorfrontal | Frontal_Sup_Medial_R | BA8 |
|  | 10.3 | 28.1 | 28.7 | 688.42 | dorsal anterior cingulate cortex | dACC | superiorfrontal | Cingulum_Ant_R | BA32 |
|  | 9.9 | 37.6 | 7.5 | 271.20 | perigenual anterior cingulate cortex | pgACC | rostralanteriorcingulate | Cingulum_Ant_R | BA11 |
| 3 | 53.9 | -28.4 | -8.9 | 635.65 | superior temporal sulcus | STS | middletemporal | Temporal_Mid_R | BA20 |
| 4 | 20.8 | -53.7 | 1.3 | 523.65 | superior parietal lobule | SPL | superiorparietal | Occipital_Sup_R | BA19 |
| 5 | 25.6 | -65.6 | 34.2 | 504.00 | lingual gyrus | LG | lingual | Lingual_R | BA19 |
| 6 | 20.8 | 52.6 | 22.2 | 327.03 | dorsolateral PFC | dlPFC | rostralmiddlefrontal | Frontal_Sup_R | BA46 |
| 7 | 50.1 | 0.4 | -32.0 | 267.16 | middle temporal gyrus | MTG | middletemporal | Temporal_Inf_R | BA20 |
| 8 | 45.7 | 11.0 | 18.2 | 178.46 | pars opercularis of inferior frontal gyrus | IFGope | parsopercularis | Frontal_Inf_Oper_R | BA48 |
| 9 | 6.4 | -29.8 | 38.9 | 128.48 | posterior cingulate cortex | PCC | posteriorcingulate | Cingulum_Mid_R | BA23 |
| 10 | 4.5 | -6.7 | 35.5 | 86.17 | posterior cingulate cortex | PCC | posteriorcingulate | Cingulum_Mid_R | BA23 |
| 11 | 36.2 | 27.4 | 39.3 | 74.13 | dorsolateral PFC | dlPFC | rostralmiddlefrontal | Frontal_Mid_R | BA46 |
| 12 | 54.9 | -49.1 | 30.9 | 46.21 | angular gyrus | AG | inferiorparietal | Angular_R | BA40 |
| 13 | 5.2 | 13.2 | 24.6 | 41.54 | anterior cingulate cortex | ACC | caudalanteriorcingulate | Cingulum_Ant_R | BA24 |
| **subcortical region and cerebellum** |  |  |  | **Area(mm3)** |  |  |  |  |  |
| 1 | 0.0 | -32.0 | 0.8 | 16640.00 | thalamus | Thal |  |  | - |

Rows with blank entries in the “Cluster Number” column correspond to subclusters of the numbered cluster immediately above.

**Supplementary Table 7.** Anatomical information of clusters from the contrast map of high bet versus low bet during confidence reporting.

| **Cluster Number** | **MNI X** | **MNI Y** | **MNI Z** | **Area(mm2)** | **Contrast** | **ROI Name** | **Abbreviation** | **Anatomical name from Desikan-Killiany atlas** | **Anatomical name from AAL atlas** | **Brodmann Area** |
|---|---|---|---|---|---|---|---|---|---|---|
| **Left** |  |  |  |  |  |  |  |  |  |  |
| 1 | -20.5 | -57.9 | 1.1 | 446.63 | H>L | lingual gyrus | LG | lingual | Lingual_L | BA19 |
| 2 | -10.0 | 35.1 | 17.2 | 272.66 | H>L | dorsal anterior cingulate cortex | dACC | rostralanteriorcingulate | Cingulum_Ant_L | BA24 |
| 3 | -12.2 | 16.9 | 37.0 | 48.64 | H>L | dorsal anterior cingulate cortex | dACC | superiorfrontal | Cingulum_Ant_L | BA32 |
| 4 | -33.3 | 8.1 | -12.3 | 33.22 | H>L | anterior insular cortex | AIC | insula | Insula_L | BA47 |
| **Right** |  |  |  |  |  |  |  |  |  |  |
| 1 | 20.8 | -52.5 | 1.2 | 520.77 | H>L | lingual gyrus | LG | lingual | Lingual_R | BA19 |
| 2 | 8.9 | 33.7 | 15.0 | 338.68 | H>L | dorsal anterior cingulate cortex | dACC | rostralanteriorcingulate | Cingulum_Ant_R | BA24 |
| 3 | 48.2 | 25.9 | 5.2 | 178.56 | H>L | pars triangularis of inferior frontal gyrus | IFGtri | parstriangularis | Frontal_Inf_Tri_R | BA45 |
| **subcortical region and cerebellum** |  |  |  | **Area(mm3)** |  |  |  |  |  |  |
| 1 | -15.8 | -41.9 | -2.1 | 2560.00 | H>L | thalamus | Thal |  |  |  |
| 2 | -7.9 | -0.7 | 4.6 | 2232.00 | H>L | Left-Hippocampus | L.Hipp |  |  |  |

**Supplementary Table 8.** Anatomical information of clusters from the contrast map of good versus poor metacognitive trials during confidence reporting.

| **Cluster Number** | **MNI X** | **MNI Y** | **MNI Z** | **Area(mm2)** | **Contrast** | **ROI Name** | **Abbreviation** | **Anatomical name from Desikan-Killiany atlas** | **Anatomical name from AAL atlas** | **Brodmann Area** |
|---|---|---|---|---|---|---|---|---|---|---|
| **Right** |  |  |  |  |  |  |  |  |  |  |
| 1 | 44 | 29.5 | 0.4 | 572.24 | good<poor | pars triangularis of inferior frontal gyrus | IFGtri | parstriangularis | Frontal_Inf_Tri_R | BA47 |

**Supplementary Table 9.** Number of subjects in different statistical analysis.

| Statistical analysis | **Hard level** | **Medium level** | **Easy level** |
|---|---|---|---|
| RDM accuracy: two-way repeated-measures ANOVA assessed the effects of block type and difficulty level on accuracy of the primary task (Fig. 1B) | **25** | **25** | **25** |
| DS accuracy: one-way repeated-measures ANOVA (Fig. 1C) | **25** | **25** | **25** |
| RTpr : MCB versus DSB | **27** | **26** | **26** |
| RTpr : high bet versus DSB (Fig. 1F) | **26** | **26** | **26** |
| RTpr : low bet versus DSB (Fig. 1F) | **27** | **25** | **24** |
| Correlation between ΔRT of all trials and meta-d’ | **26** | **26** | **25** |
| Correlation between ΔRT of high-bet trials and meta-d’ (Fig. 1G) | **–** | **26** | **–** |
| Correlation between ΔRT of low-bet trials and meta-d’ (Fig. 1G) | **–** | **25** | **–** |
| Correlation between ΔRT of all trials and d’ (Fig. 1H) | **–** | **26** | **–** |
| Correlation between ΔRT of all trials and meta-d’/d’ | **–** | **26** | **–** |
| RTpr : two-way repeated measures ANOVA to test the effects of confidence level, task difficulty, and their interaction on the RTpr | **22** | **22** | **22** |
| RTcr : three-way repeated measures ANOVA (only include hard and medium levels) | **19** | **19** | **–** |
| RTcr : high bet versus low bet (Supplementary Fig. 2A) | **26** | **26** | **24** |
| RTcr versus RT of DS (Supplementary Fig. 2B) | **27** | **26** | **26** |

